# Stress granule formation in *Drosophila* ovaries occurs independently of ISR and TOR activation via seeding on P-body sequestered mRNAs

**DOI:** 10.64898/2026.12.17.774940

**Authors:** M. Rebecca Glineburg, Shira Ehrlich, Carolee Nguyen, Kylo B. Nguyen, Yoadan Tora, Eunice Yunji Jung, Jaclyn Pak, Jenna Kimborowicz, Jackie Orellena-Mejia, Kirby Williams, Hannah Adoian

## Abstract

Ribonucleoprotein (RNP) granules have critical functions in oogenesis and many respond to environmental stress. However, whether stress granules themselves exist as distinct RNP granules in the female germline is unclear. Here we show that most cells in the *Drosophila* ovary are able to form Rin positive stress granules in response to heat shock and sodium arsenite, while early-stage oocytes cannot. We find that in contrast to somatic cells within the ovary, stress granules in germ cells are not distinct RNP granules but instead form through seeding of stress granule proteins on translationally stalled mRNAs recruited first to P-bodies. Further, heat shock and sodium arsenite-induced stress granule formation in both germ cells and somatic cells of the *Drosophila* ovary occurs independently of ISR activation, TOR activation, and Torc1 inhibition. Together these data reveal noncanonical stress granule formation mechanisms at play in *Drosophila* ovaries and support a role for P-body-stress granule hybrid granules in germ cell stress responses.

## Introduction

Stress granules and P-bodies are classically thought to be two distinct, yet cooperative, ribonucleoprotein (RNP) condensates that regulate translational inhibition through RNA sequestration mechanisms. Extensive studies in cell culture have identified different mechanisms for stress granule and P-body formation. Stress granules form downstream of integrated stress response (ISR) activation. In mammals, the ISR acts through 4 serine/threonine kinases that respond to specific types of stress: HRI (heme deprivation), GCN2 (amino acid deprivation), PERK (misfolded proteins), and PKR (viral infection) [1, 2]. In *Drosophila*, only two ISR kinases exist: Gcn2, and Pek (orthologue of PERK), with both Gcn2 and Pek responding to oxidative stress [3]. When activated, the ISR kinases phosphorylate initiation factor eIF2α, and inhibit ternary complex formation, effectively preventing AUG-initiated translation. This results in ribosomal runoff, allowing unprotected mRNAs to be bound by RNA binding proteins, initiated by the stress granule nucleator G3BP (Rin in *Drosophila*) and sequestered into stress granules during stress. These events are transient and stress granules dissolve upon resolution of stress. Increasing evidence also supports a role for stress granules as cell signaling hubs that regulate RNA metabolism including splicing, mRNA decay, translation, mRNA silencing, and other cell signaling events including apoptosis, and cell growth [4].

Alternatively, P-bodies are primarily regulated by the Torc1 arm of the target of rapamycin (TOR) pathway which responds primarily to nutrient availability, although other stressors (including heat shock and oxidative stress) have been shown to inhibit this pathway [5–9]. When nutrients are available, Torc1 phosphorylates translation inhibitor 4E-BP1, preventing it from sequestering cap binding protein eIF4E. When nutrients are limited, Torc1 is inhibited, causing unphosphorylated 4E-BP1 to sequester eIF4E and prevent cap-dependent translation [10–12]. P-bodies exist constitutively in the absence of stress to translationally regulate, store, and transport specific mRNAs [13, 14].

The vast majority of work investigating stress granule and P-body biology has utilized somatic cell culture [6, 15–21]. Ovaries offer a unique environment to investigate whether the classic stress granule paradigm is universal across all cell types. The *Drosophila* ovary is made up of ovarioles, which consist of 14 stages of gradually more developed egg chambers. Each egg chamber comprises three primary cell types: the oocyte, 15 nurse cells, and the surround follicle cells, which collectively act as a cyst due to cytoplasmic bridges [22]. The somatic follicle cells provide yolk proteins to the oocyte, and help make the chorion, while the fifteen nurse cells produce maternal mRNAs and proteins that are transported to the oocyte prior to fertilization [22–25]. The transport, storage and translational inhibition of nurse cell transcribed mRNAs is facilitated by P-bodies. As only a subset of mRNAs is actively translated at any given time during oogenesis, P-bodies are critical for controlling these events at each developmental stage [26, 27]. Previous studies have shown that nurse cell P-bodies enlarge in response to heat shock and nutrient deprivation, supporting a role for P-bodies as stress sensing RNP granules. In somatic cells, P-bodies regularly dock to stress granules during stress [6, 7, 21]. How these cell type differences in P-body stress responses influence stress granule proteins has been largely unexplored.

Here we show that in contrast to previous work using *Drosophila* S2 cells, *Drosophila* ovary stress granules in both somatic and germline cells form independently of the ISR and TOR pathways. Further, we find stress granule seeding mechanics differ in a cell-type specific manner, with follicle cell stress granules forming independently of P-bodies, while nurse cell stress granule proteins get recruited directly to mRNAs already sequestered within P-bodies.

## Results

### Cells within *Drosophila* ovaries form stress granules to varying degrees in response to multiple stressors

Stress granule nucleator Rin has recently been shown to form granules in *Drosophila* nurse cells in response to dithiothreitol (DTT) treatment [28]. To determine whether stress granules form in *Drosophila* ovaries in response to other stressors, we used endogenously tagged Rin-GFP and mCherry-Rin fly lines to measure changes in Rin localization and intensity under stress. Rin is ubiquitously weakly expressed in the whole fly, and robustly expressed in all ovary germ cells regardless of developmental stage (Supplemental Figure 1A). However, signal localization differs across oocyte stages in the absence of stress. Rin is uniformly diffuse in the cytoplasm of nurse cells in s2-8 oocytes, while in s9-10 oocytes, Rin has a sponge-like distribution with increased intensity towards the anterior end of the oocyte (Figure 1A *2^nd^* panel). In stage 11-14 oocytes, Rin retains a sponge-like distribution pattern evenly distributed across the oocyte, similar to that seen for other RNP proteins [29, 30] (Figure 1A). Based on these localization differences, we grouped oocytes into three developmental categories for our analyses: early-stage: s2-8, mid-stage: s9-10, and late-stage: s11-14. Nurse cells were classified slightly differently based on known stress sensing stages and RNP granule activity. Apoptotic checkpoints have previously been identified at germarium stage 2a/2b and stage 8 in response to nutrient deprivation [31], and P-bodies get noticeably larger between stages 6 and 7, presumably due to increased requirements for *osk* mRNA localization during pre-vitellogenesis [5, 9]. Thus, we categorized early-stage nurse cells as s2-5 (prior to increased P-body activity), mid-stage nurse cells as s6-8 (increased P-body prior to vitellogenesis) and late-stage nurse cells as s9-12 (after vitellogenesis). To ensure dissected ovaries do not experience stress at baseline conditions we measured stress granule appearance in ovaries kept at 25°C in fly media over the course of three hours. We observed faint Rin granule formation in nurse cells and oocytes across all time points in ∼20% of egg chambers, and negligible Rin granule formation in follicle cells across time (Figure 1B-D).

**Figure 1:**
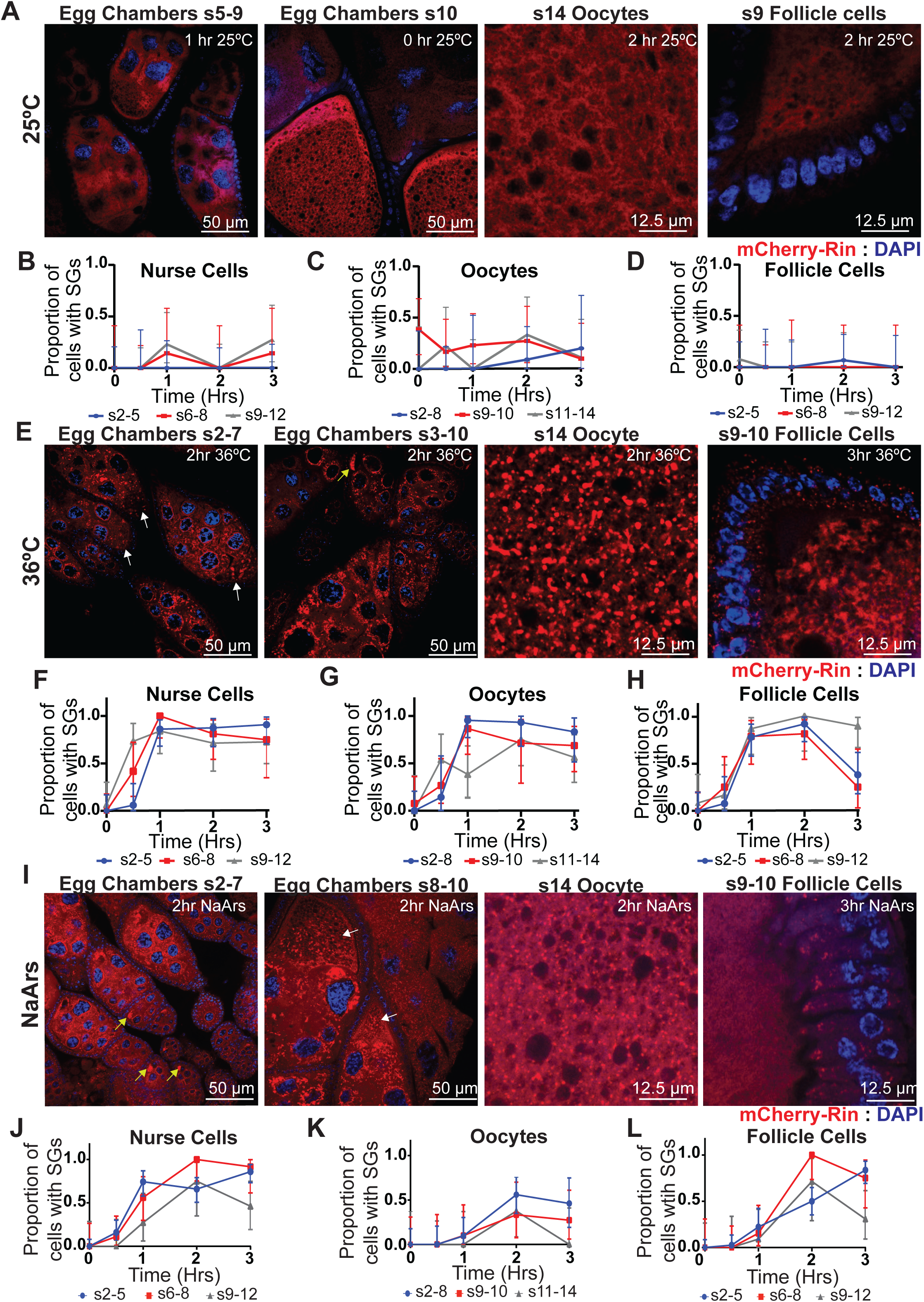
Stress response in Drosophila ovaries. A) Representative images of nurse cells and oocytes from Drosophila ovaries expressing endogenously tagged mCherry-Rin exposed to 25°C at indicated times. B-D) Quantification of Rin granule+ cells over time in nurse cells (B) oocytes (C) and follicle cells (D) exposed to 25°C across different developmental stages. Ns: nurse cells: s2-5 ≥ 8, s6-8 ≥ 7, s9-12 ≥ 11; oocytes: s2-8 ≥ 5, s9-10 ≥ 10, s11-14 ≥ 7; follicle cells: s2-5 ≥ 8, s6-8 ≥ 6, s9-12 ≥ 9. E) Representative images of nurse cells and oocytes from Drosophila ovaries expressing endogenously tagged mCherry-Rin exposed to 36°C at indicated times. Yellow arrows point to early-stage oocytes, white arrows point to mid-stage oocytes. F-H) Quantification of Rin granule+ cells over time in nurse cells (F) oocytes (G) and follicle cells (H) exposed to 36°C across different developmental stages. Ns: nurse cells: s2-5 ≥ 17; s6-8 ≥ 8; s9-10 ≥ 14; oocytes: s2-8 ≥ 7, s9-10 ≥ 7; s13-14 ≥ 8. I) Representative images of nurse cells, oocytes and follicle cells from *Drosophila* ovaries expressing endogenously tagged mCherry-Rin exposed to 500uM NaArs for indicated times. Yellow arrows point to early-stage oocytes, white arrows point to mid-stage oocytes. J-L) Quantification of Rin granule+ cells over time in nurse cells (J) oocytes (K) and follicle cells (L) exposed to 500uM NaArs across different developmental stages. Ns: nurse cells: s2-5 ≥ 39; s6-8 ≥ 12; s9-12 ≥ 8); oocytes: s2-8 ≥ 13; s9-10 ≥ 9; s11-14 ≥ 7); follicle cells: s2-5 ≥ 27; s6-8 ≥ 10; s9-12 ≥ 7.B-D, F-H, and J-L) Error bars represent the upper and lower bounds of a 95% confidence intervals using binomial exact method.

In contrast, when ovaries were treated with 36°C heat shock across three hours, we observed differential stress granule formation between nurse cells and oocytes, and across egg chamber developmental stages (Figure1E-H). Within one hour, most nurse cells across stages formed robust stress granules that intensified in signal by 2 hours (Figure 1F). In early-stage nurse cells, Rin localized to perinuclear rings in addition to round cytoplasmic granules. In mid- and late-stage nurse cells, Rin granules in the cytoplasm were less spherical, and more mesh-like, and perinuclear rings in late-stage nurse cells were less defined. Oocytes had a less robust stress granule formation than nurse cells, but had a similar onset and peaking of granule formation following stress induction (Figure 1G). In early-stage oocytes, Rin signal intensity increased without obvious granules present (figure 1E *yellow arrow*). In mid-stage oocytes, Rin occasionally appeared in distinct granules, while in other oocytes, granule formation was less apparent (Figure 1E *white arrows*). In late-stage oocytes, Rin formed round cytoplasmic granules that were uniform across the oocyte. Stress granules in follicle cells similarly peaked around 1 hour following heat shock, but were less apparent by 3 hours (Figure 1H).

In NaArs treated ovaries, we found a largely similar response as with heat shock for nurse cells, but noticed a later and weaker onset of granule formation in oocytes that decreased by 3 hours (Figure 1I-K). Follicle cells also formed NaArs-induced stress granules over time with peak granule formation occurring at two hours and also reducing by 3 hours (Figure 1L). Additional stressors, including nutrient deprivation and hypoxia, resulted in no or very few Rin granules forming respectively, indicating Rin granule formation is not a universal response to exogenous stress (Supplemental Figure 1B-C).

### Rin-GFP localizes with other stress granule proteins during stress

Next, we determined whether these Rin granules contain other stress granule proteins. dFMR1 is a well characterized bona fide stress granule protein with important roles in oocyte development [32, 33]. It typically appears diffuse in ovaries, with elevated concentrations in s6-8 oocytes [34]. We found, under no stress conditions, that Rin-GFP did not obviously localize with dFMR1 in nurse cells, or s9-10 oocytes, but had strong association with dFMR1 in s6-8 oocytes, consistent with both Rin and dFMR1 being diffuse in that cell type and both having roles in regulating Orb expression in developing oocytes [34, 35]. Upon heat shock and NaArs stress, colocalization of Rin with dFMR1 did not change in s6-8 oocytes, but it increased in granules in nurse cells across all stages and in s9-10 oocytes (Supplemental Figure 2A-B). Another commonly associated SG marker, polyA binding protein (pAbp) did not obviously colocalize with Rin in no stress samples. There was a significant increase in Rin signal that overlapped with pAbp signal across all cell types with heat shock and NaArs induced stress, but pAbp remained relatively diffuse with stress, making it difficult to assess whether any direct interactions were taking place (Supplemental Figure 2C-D).

### Rin-GFP localizes with P-bodies during stress

Rin relocalization to perinuclear rings and cytoplasmic granules, as well as increased signaling in s2-8 oocytes is reminiscent of well-known P-body localization patterns in ovaries during stress [9, 36, 37]. Thus, we wondered whether Rin may be interacting with P-bodies during stress. We utilized two previously characterized endogenously tagged P-body reporter flies Tral-RFP and Me31B-GFP in combination with eGFP-Rin and mCherry-Rin reporter flies respectively [28, 29], and quantified proportion of Rin signal above diffuse cytoplasmic signal that colocalized with Tral signal in P-bodies. Tral-RFP; eGFP-Rin expressing ovaries exposed to no stress showed very little overlap of Rin and Tral in nurse cells and mature oocytes (Supplemental Figure 3A-B). Rin remained diffuse in the cytoplasm while Tral localized to tiny foci within nurse cells as expected for a P-body protein. Overlap was observed in early and mid-stage oocytes, similar to patterns seen with dFMR1. Upon treatment with heat shock or NaArs, both Rin and Tral localization in nurse cells shifted to larger cytoplasmic granules and perinuclear rings (Supplemental Figure 3A). In early-stage oocytes, signal remained diffuse but intensified, while in mid-stage oocytes, larger granules containing both Rin and Tral were visible. ∼50% of late-stage oocytes had noticeable Rin-granules that highly colocalized with Tral, while ∼50% did not have any granules and showed weak association with Tral above threshold. These changes correlated with a significant increase in Rin signal that overlapped with Tral signal in both nurse cells and oocytes across developmental stages (Supplemental Figure 3B). Rin-GFP similarly colocalized with P-body proteins Me31B and Cup in nurse cells and oocytes across stages (Supplemental Figure 3C-E). These colocalization observations made it clearer that the weaker Rin granules observed within mid-stage oocytes were potentially influenced by P-body localization patterns in those cell types, which also appear larger, weaker in signal, and less defined.

These differences in stress granule appearance across cell types and developmental stages, and the significant overlap of Rin with P-body proteins suggested that Rin may be seeding on P-bodies. However, extensive work in somatic cell culture, supports P-bodies and stress granules as at least starting out as distinct RNP granules with P-bodies merely docking on stress granules during stress [3, 6, 7, 18, 21, 38–40]. Other reports have found that prolonged stress or overexpression of certain RBPs can result in fused stress granule P-body hybrids overtime [21, 41]. To determine if germ cell stress granules seed on P-bodies or whether these two RNP granules gradually merge overtime, we performed a time course experiment to track stress granule formation. Ovaries expressing both Me31B-GFP (P-body marker) and Rin-mCherry were exposed to 36°C (Figure 2) and 500uM NaArs (Supplemental Figure 4) over the course of two hours. We found in germ cells exposed to 36°C, Rin never formed granules independently of Me31B. Instead, we saw a gradual increase in Rin accumulation within P-body granules over the course of two hours which led to an increase in Pearson correlation between Rin and Me31B overtime (Figure 2A (*see inlays*)-E). In contrast, Me31B granule size increased within 30 minutes while Me31B signal within the granules was largely unaffected overtime across all cell types and developmental stages (Figure 2F-G). Curiously, when we looked at 36°C induced granule formation in the follicle cells, Rin and Me31B had less signal overlap compared to what we observed in germ cells (Figure 2H). In these cells, both Rin granules and to a lesser extent, Me31B granules, increased in size and intensity over time (Figure 2I-J).

**Figure 2:**
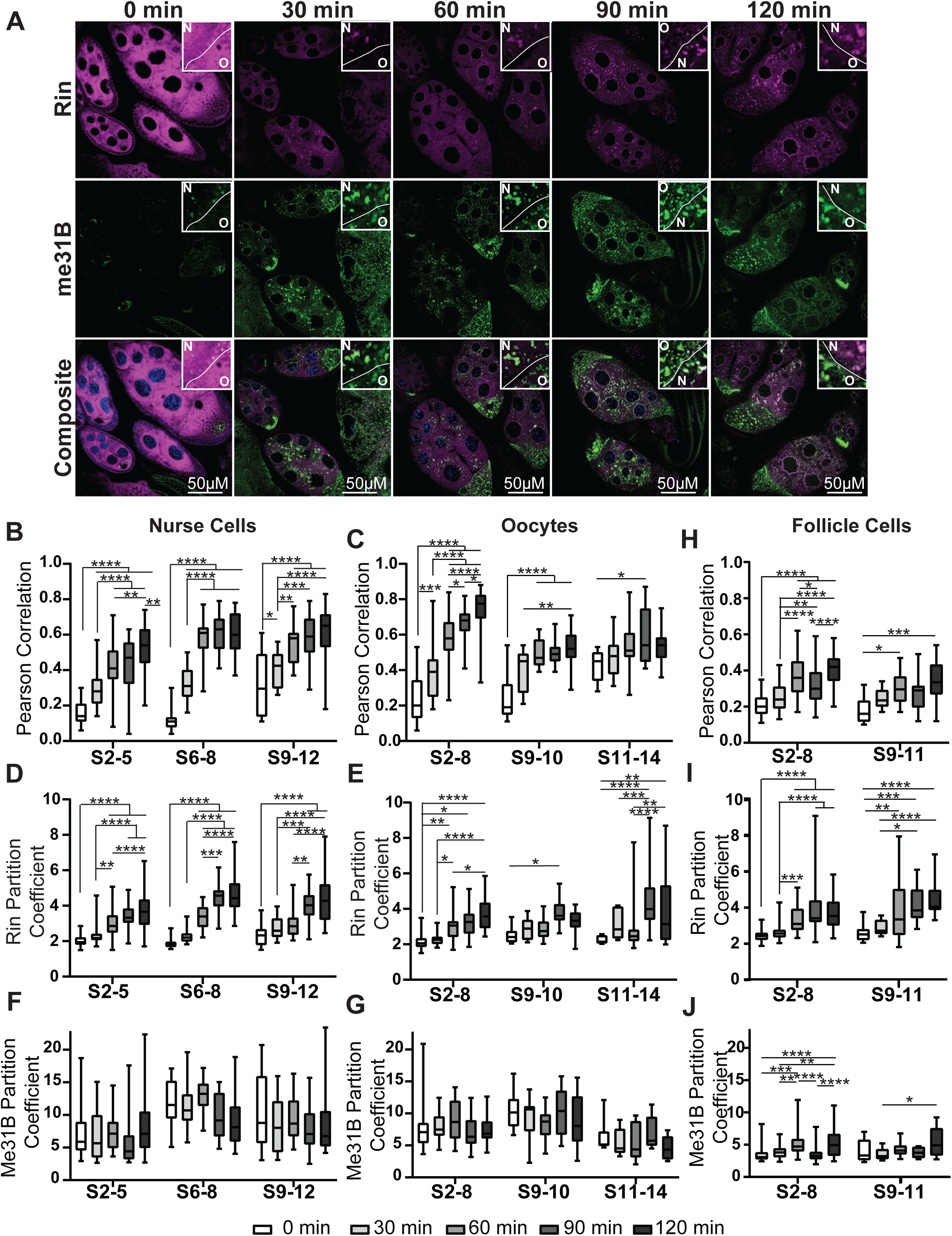
Heat shock-induced stress granule formation differs across time, cell types and developmental stages. A) Representative IHC images of Me31B-GFP; mCherry-Rin positive ovaries exposed to 36°C at indicated time points. *Inlays* are zoomed in portions of nurse cell (N) and oocyte (O) boundaries in mid-stage egg chambers. B, C, H): Pearson correlation of GFP and mCherry signal across developmental stages and time for nurse cells (B), oocytes (C), and Follicle cells (H). D, E, I) Quantification of Rin partition coefficient of nurse cells (D), oocytes (E), and follicle cells (I). F, G, J) Quantification of Me31B partition coefficient of nurse cells (F), oocytes (G), and follicle cells (J). Bars represent quartiles +/-, Ns: nurse cells ≥ 14, oocytes ≥ 6, follicle cells ≥ 8. Two-way ANOVA + Tukey’s multiple comparisons test, **p ≤ 0.001, ***p ≤ 0.0001, ****p ≤ 0.00001.

Similar observations were made for NaArs induced granules. Rin and Me31B signals progressively colocalized overtime in both nurse cells and oocytes (Supplemental Figure 4A-C). This was not due to movement of granules but rather increased Rin signal on P-bodies overtime (Supplemental Figure 4A (*see inlays*), D-E). In mid- and late-stage nurse cells and early oocytes, Me31B size increased within 30 minutes while Me31B signal increased within the first hour and began to decrease thereafter. In early nurse cells and mid and late-stage oocytes, Me31B intensity was not significantly altered during stress (Supplemental Figure 4F-G). In follicle cells, Me31B and Rin had even weaker colocalization following NaArs treatment compared to 36°C induced stress (Supplemental Figure 4H), despite a gradual increase in Rin granule intensity over the course of two hours (Supplemental Figure 4I). This was likely mediated by minimal changes in Me31B granule intensity over time (Supplemental Figure 4J).

### Rin localization with P-bodies differs in germ cells vs somatic cells

To further investigate differences in somatic and germ cell stress granule formation, we measured Rin granule size and Me31B positive fractions within each Rin granule in both follicle cells and nurse cells across mid-stage egg chambers. Nurse cells consistently had larger heat shock and NaArs-induced granules compared to follicle cells (Figure 3A-B & Supplemental Figure 5A-B). Further, nurse cells consistently had larger fractions of Me31B within their granules compared to follicle cells (Figure 3C-D). While we did observe statistically significant correlations between granule size and Me31B fraction in both follicle and nurse cells exposed to 36°C and NaArs, this relationship was weak, indicating other factors likely influence differential Rin and Me31B interactions across somatic and germ cells (Supplemental Figure 5C-F). Further we rarely observed >80% Me31B positive stress granules in follicle cells (Supplemental Figure 5C-D), while this was a frequent occurrence in nurse cells (Supplemental Figure 5E-F.). When we looked closer at these Rin-Me31B interactions, we found different localization patterns between follicle cells and nurse cells. Follicle cells were more likely to have P-bodies “docking” on stress granules, whereas nurse cells were more likely to have Rin directly on top of the P-body (Figure 3A-B *inlays*). This distinct localization pattern led us to ask whether the canonical upstream requirements for stress granule formation still applied in *Drosophila* ovaries.

**Figure 3:**
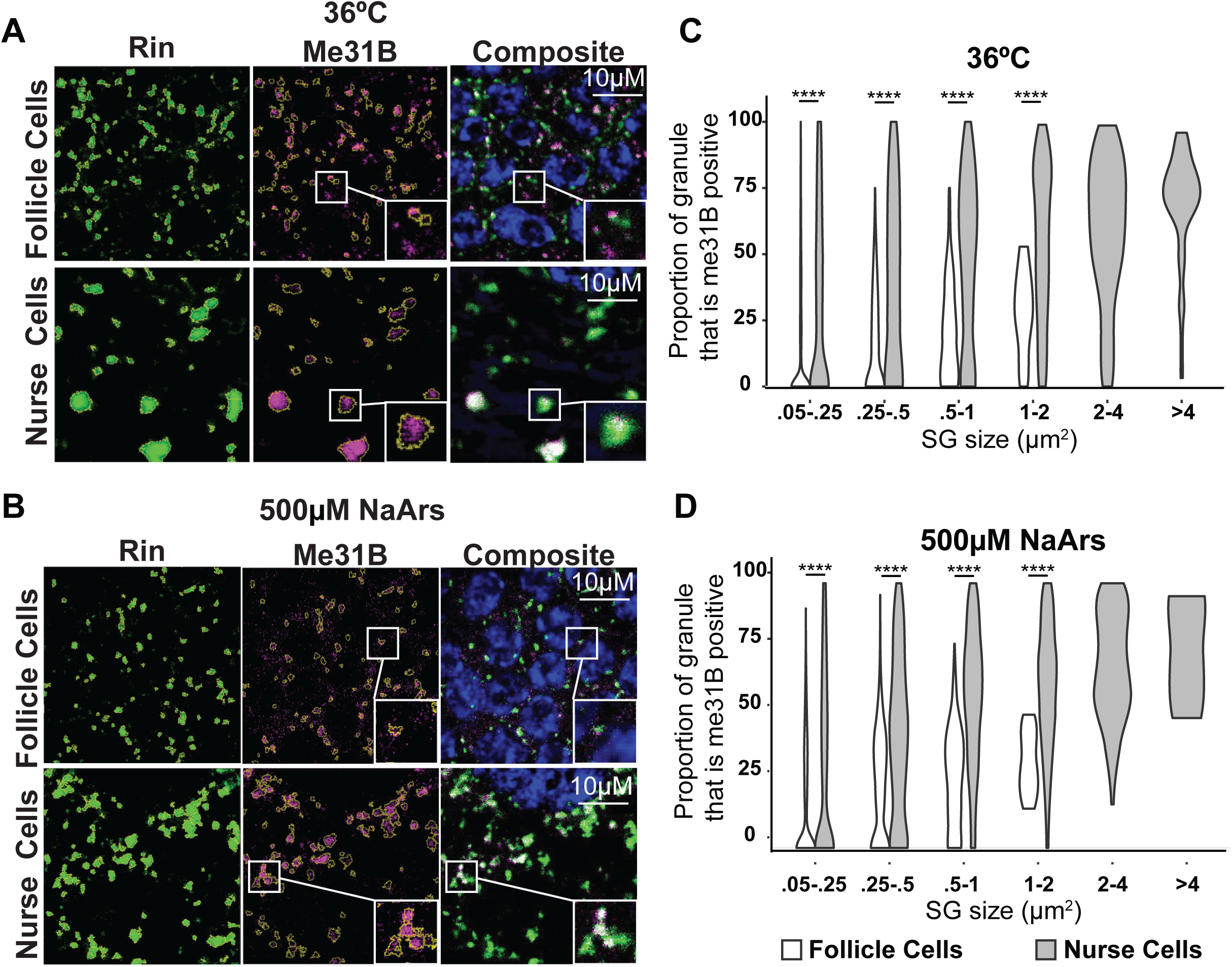
Rin forms hybrid RNP granules with P-bodies in germ cells during stress. A-B) Representative IHC images of Me31B-GFP; mCherry-Rin ovaries exposed to 2 hrs of 36°C (A) or 500uM NaArs (B). Yellow overlay= Rin+ granule outline. C-D) Quantification of A and B respectively showing how much of a Rin+ granule also contains Me31B signal as it relates to granule size and cellular origin. Kolmogorov-Smirnov nonparametric test, N: 0.5-.25uM^2^ ≥ 864; .25-.5uM^2^ ≥375; .5-1uM^2^ ≥166; 1-2uM^2^ ≥16, ****p ≤ 0.0001.

### Stress granule formation in *Drosophila* ovaries is independent of an active ISR

Previous work has shown NaArs induced stress granules in *Drosophila* S2 cells are p-eIF2α dependent, while heat shock induced stress granules are p-eIF2α independent and Torc2 dependent [3, 42]. To determine if these mechanisms were preserved in *Drosophila* ovaries, we first measured ISR activation in WT ovaries exposed to NaArs or heatshock for 1.5 hrs (a timepoint where we consistently saw robust stress granules). We first noted that our no stress control had elevated p-eIF2α levels (Figure 4A-B). This is consistent with previous reports showing elevated ISR activity in developing oocytes in other species [43, 44]. When ovaries were incubated at 36°C, p-eIF2α levels were reduced relative to the no stress control, which has also previously been reported in *Drosophila* cell lines [3, 42]. In contrast, NaArs induced a modest increase in p-eIF2lapha levels compared to a no stress control.

**Figure 4:**
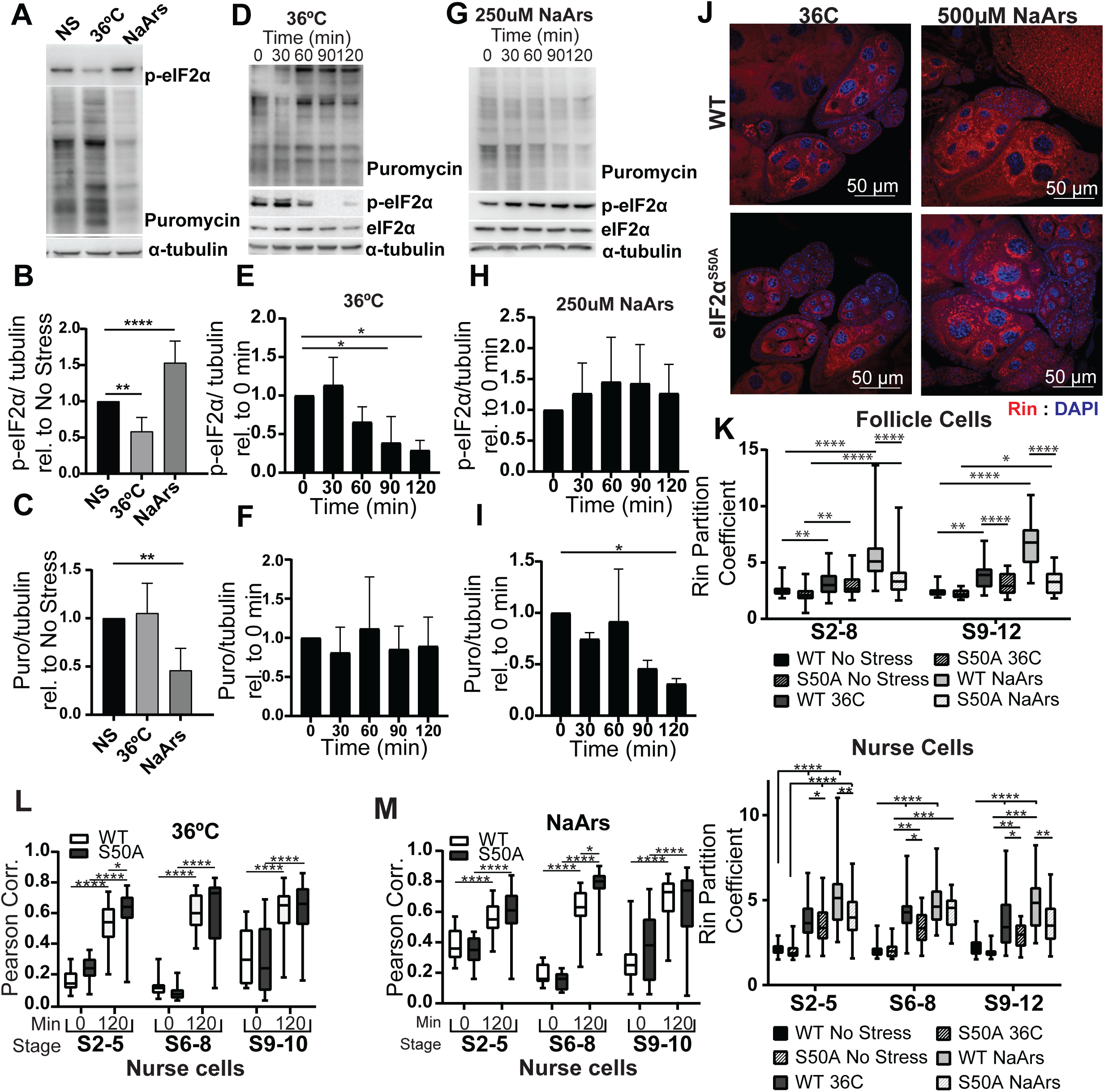
*Drosophila* ovary stress granule formation occurs independently of an active ISR. A) Representative western blot and SUnSET Assay (puromycin) of lysates from WT ovaries exposed to no stress (NS), 36°C or 250uM NaArs for 1.5 hours. α-tubulin= loading control, p-eIF2α= control for ISR activation. B-C) Quantification of A. D) Representative western blot and SUnSET assay of lysates from WT ovaries exposed to 36°C for indicated times. eIF2α= controls for changes in total eIF2α levels. E-F) Quantification of D. G) Representative western blot and SUnSET assay of lysates from WT ovaries exposed to 250µM NaArs for indicated times. eIF2α= controls for changes in total eIF2α levels. H-I) Quantification of G. B-C, E-F, H-I) Bars represent mean +/- stdev. One-way ANOVA with Dunnett’s multiple comparisons. B-C, F) N= 6, **p ≤ 0.01, ****p≤ 0.0001. E, H-I) N= 3, *p ≤ 0.05. J) Representative IF images of WT and eIF2α^S50A^ ovaries expressing mCherry-Rin and exposed to indicated stressors for 2 hrs. K) Quantification of Rin partition coefficient in WT and eIF2α^S50A^ follicle cells (*Top)* and nurse cells *(bottom*) exposed to indicated stressors. L-M) Quantification of Pearson correlation between mCherry-rin and Me31B-GFP in the presence of 36°C (K) or 500uM NaArs (L) for 2 hrs. K-M) Two-way ANOVA with Tukey’s multiple comparisons test K) Ns: s2-5 ≥ 22; s6-8 ≥ 9; s9-12 ≥ 17. L) Ns: s2-5 ≥ 11; s6-8 ≥ 10; s9-12 ≥ 14. M *top* Ns: s2-5 ≥ 34; s6-8 ≥ 17; s9-12 ≥ 18; M *bottom* Ns: s2-5 ≥ 49; s6-8 ≥ 18, s9-12 ≥ 25. *p<0.05 **p ≤ 0.01, ***p ≤ 0.001, ****p ≤ 0.0001

As translation is tightly controlled in germ cells, we also wondered how these stressors would impact global translation. Consistent with p-eIF2α levels, *Drosophila* ovaries treated with 36°C heat shock had similar levels of translation compared to untreated ovaries, while NaArs treated ovaries had reduced levels of translation as measured by incorporation of puromycin via the Surface Sensing of Translation (SUnSET) assay (Figure 4A & C) [45]. This former result was surprising given previous studies have shown heat shock induced translational inhibition in S2 cells [3].

To assess whether the ISR is turned on more robustly at earlier time points, we performed a time course experiment to measure p-eIF2α and puromycin incorporation during stress at different time points. We observed a gradual significant decrease in p-eIF2α, but no change in translation for heat shock induced stress (Figure 4D-F). In contrast, we saw little change in p-eIF2α levels with NaArs stress yet a steady decline in translation over time (Figure 4G-I). These stress specific impacts on translational and minimal evidence for ISR activation made us wonder if the ISR is required for stress granule formation in *Drosophila* ovaries at all.

We utilized an eIF2α phospho-null mutant, eIF2α^S50A^ [46], to determine how stress granule formation is impacted by ISR inhibition. We confirmed via western blot that this mutant was unable to phosphorylate eIF2α in response to both heat shock and NaArs induced stress in both a WT and mCherry-Rin+ background (Supplemental Figure 4A-B and data not shown). Surprisingly, NaArs still induced translational inhibition in this mutant (Supplemental Figure 6A & C). Under no stress, WT and eIF2α^S50A^ mutant ovaries did not have stress granules. However, upon heat shock and NaArs induced stress, this eIF2α^S50A^ mutant was able to robustly form stress granules that colocalized with Me31B (Figure 4J-L). Heat shock induced stress granules in eIF2α^S50A^ mutant follicle, nurse cells, and oocytes had stronger colocalization with Me31B, but slightly reduced overall intensity compared to those in WT egg chambers for some developmental stages (Figure 4J-L and Supplemental Figure 6D-F).

NaArs induced stress granules had reduced signal intensity in eIF2α^S50A^ mutant follicle cells compared to WT across all stages, but no change in colocalization with Me31B across genotypes or stress conditions (Figure 4J-K *top*). However, we observed a less robust increase in stress granule intensity in eIF2α^S50A^ mutant nurse cells and oocytes, and in some instances observed stronger correlation between Rin and Me31B signal relative to WT (Figure 4K *bottom*, M & Supplemental Figure 6F-H). These results suggest p-eIF2α is not *required* for heat shock or NaArs induced stress granule formation in germ cells, but may assist in strengthening stress granule formation under both stressors. In contrast, NaArs induced stress granules in follicle cells were more dependent on eIF2α phosphorylation.

### Stress granule formation in Drosophila ovaries is independent of TOR

Torc2 has previously been implicated in heat shock induced stress granule formation in some *Drosophila* cells and tissue [42]. To determine if this is the primary pathway required for stress granule formation in ovaries, we first investigated whether any arm of TOR was activated in response to heat shock. We found no difference in p-4E-BP1 levels but observed a gradual and significant decrease in p-AKT as well as a noticeable decrease in AKT levels in response to heat shock (Figure 5A-C). Similarly, we saw no difference in p-4E-BP1 levels in response to NaArs, but did observe a modest increase in p-AKT levels at 30 minutes in NaArs that gradually decreased overtime (Figure 5D-F). The lack of change in p-4E-BP1 and decrease in p-AKT suggests TOR activity is likely not essential for stress granule formation. To further confirm, we investigated stress granule formation in a previously verified *Sin1* loss of function mutant [42]. Sin1, along with Rictor, is an obligate component of the Torc2 complex. LOF of either Rictor or Sin1 disrupts kinase activity [47, 48]. *Sin1^-/-^* flies had significantly reduced *Sin1* mRNA expression relative to WT, but had no change in *Rictor* mRNA expression (Supplemental Figure 7A). Due to limitations in primer design, we suspect low *Sin1* expression in the *Sin1^-/-^* mutant is likely due to DNA contamination and not a reflection of actual *Sin1* mRNA. When we compared WT ovaries to *Sin1^-/-^* ovaries, neither formed stress granules in a no stress condition. When exposed to 36°C heat shock or NaArs, stress granules were able to form to similar extents in both WT and *Sin1^-/-^* ovaries in nurse cells, oocytes, and follicles cells (Figure 5G-H). Collectively, these data indicate Torc2 is not required for stress granule formation in both germ and somatic cells within *Drosophila* ovaries.

**Figure 5:**
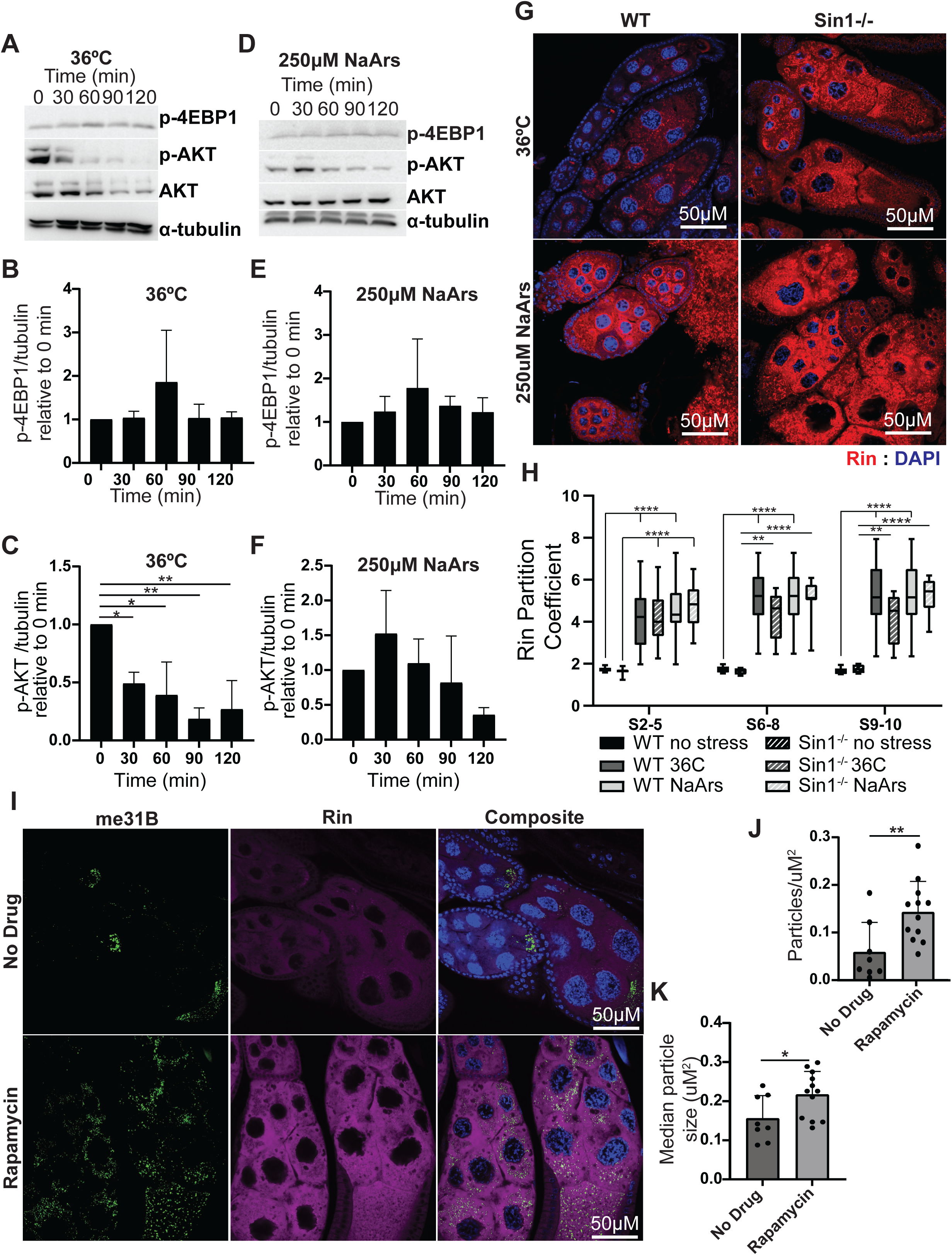
*Drosophila* ovary stress granule formation occurs independently of TOR activation. A) Representative western blot of lysates from WT ovaries exposed to 36°C for indicated times. p-4EBP1= indicates Torc1 activation, p-AKT= indicates Torc2 activation, AKT= indicates changes in total AKT levels, α-tubulin=loading control. B-C) Quantification of A. D) Representative western blot of lysates from WT ovaries exposed to 250µM NaArs for indicated times. E-F) Quantification of D. Bars represent mean +/- stdev. Unpaired Welch’s t-test with Bonferroni correction, n= 3. G) Representative IF images of WT or Sin1^-/-^ ovaries expressing mCherry-Rin and exposed to indicated stressors for 2 hrs. H) Quantification of Rin partition coefficient in WT and Sin1^-/-^ nurse cells exposed to indicated stressors. Two-way ANOVA, with Tukey’s multiple comparison test. Ns: s2-5 ≥ 11; s6-8 ≥ 4, s9-10 ≥ 4. **p ≤ 0.01, ****p ≤ 0.0001. I) Representative IF images of Me31B-GFP; mCherry-Rin expressing ovaries treated with no drug or 1mM Rapamycin for 2 hours. J-K) Quantification of number of particles/uM^2^ (J), and median particle size/egg chamber (K). Bars represent means +/- stdev. J) Mann-Whitney test, n≥ 8, **p<0.01; K) Welch’s t-test, n≥ 8, *p<0.05.

Inhibition of Torc1 leads to translational inhibition by preventing eIF4E cap binding. This process is primarily regulated through nutrient availability. Previous work has shown P-bodies in *Drosophila* ovaries enlarge in response to nutrient deprivation [5, 9], but our initial studies looking at nutrient deprivation over the course of days, found no evidence of stress granule formation (Supplemental Figure 1C). To determine if acute Torc1 inhibition could induce stress granules in *Drosophila* ovaries, we treated Me31B-GFP; mCherry-Rin expressing ovaries with either a no drug control or the Torc1 inhibitor Rapamycin. Rapamycin has previously been shown to work in flies [49, 50], and we found that in ovaries it led to an increase in both P-body number and size in s9-10 nurse cells relative to the no drug control (Figure 5I-K). However, we did not observe any noticeable stress granule formation with this treatment, indicating Torc1 inhibition does not promote stress granule formation in *Drosophila* ovaries despite increasing P-body size (Figure 5I). Similarly, Torc1 inhibition did not prevent 36°C or NaArs-induced stress granule formation (Supplemental Figure 7B).

### Stress granules seed on mRNAs recruited to P-bodies during stress

Our data so far suggest stress granule formation within germ cells of the *Drosophila* ovary is not dependent on translational inhibition, ISR activation or TOR modulation. Given these unexpected results, we next asked if these granules required RNA for seeding. Ovaries were pretreated with media +/- RNase A for 30 minutes prior to stress induction with either NaArs or heat shock for 1.5 hours. DAPI weakly binds RNA and we consistently have observed low level DAPI staining in the cytoplasm of nurse cells [51]. We used this interaction to confirm RNase activity. In media only samples, DAPI signal was noticeable in nurse cell cytoplasm (Figure 6A). However, in RNase treated ovaries, we observed minimal cytoplasmic staining indicating RNase was efficiently getting into the ovaries. However, RNase did not largely impact stress granule or P-body formation under heat shock or NaArs treatment (Figure 6A-C). These results suggest either that RNA is not required for these granules to form, or more likely, that the RNAs required for granule formation are protected from RNase by various RNA binding proteins.

**Figure 6:**
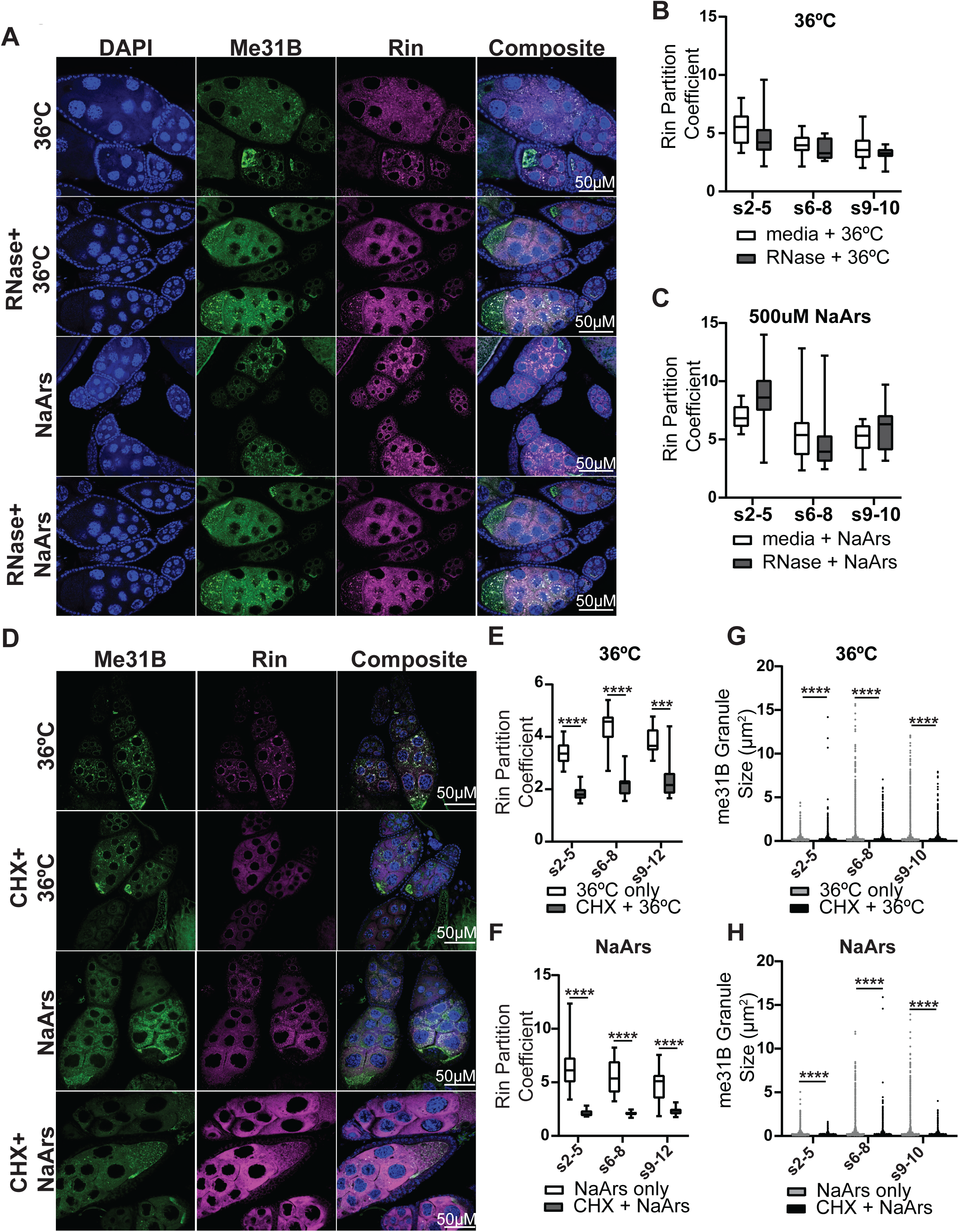
CHX inhibits stress granule formation in *Drosophila* ovaries. A) Representative IHC images of Me31B-GFP; mCherry-Rin ovaries +/- 500ug/ml RNase for 30 min followed by 36°C or 500uM NaArs for 1.5 hrs. B-C) Quantification of Rin partition coefficient for ovaries exposed to 36°C (B) or 500uM NaArs (C) determined from images in A. D) Representative IHC images of Me31B-GFP; mCherry-Rin ovaries exposed to 50ug/mL CHX for 30 min, followed by 36°C or 500uM NaArs for 1.5 hours. E-F) Rin partition coefficients for nurse cells exposed to 36ّ°C (E) or 500uM NaArs (F). B-C & E-F) Two-way ANOVA with Sidak’s multiple comparisons test. Ns: 36°C ≥ 8; 500uM NaArs ≥ 11. **p ≤ .01, ***p ≤ .001, ****p ≤ 0.0001. G-H) Me31B-GFP granule size distribution in s5-10 nurse cells in 36°C (G) or 500uM NaArs (H) +/- CHX pretreatment. G-H) Mann Whitney test, n ≥ 3128 (G) and n ≥ 1278 (H) granules analyzed from following number of nurse cells from individual egg chambers: H): s2-5 ≥ 15, s6-8 ≥ 11, s9-10 =8; G): s2-5 ≥ 9, s6-8 ≥ 11, s9-10 ≥ 8. ****p<0.0001.

To more specifically address whether and which RNAs are required for stress granule seeding, we next asked if translationally competent mRNAs were required for seeding. In classic models, stress granules nucleate on naked mRNAs following ribosomal runoff caused by inhibition of translation initiation. To test this model, we pretreated WT ovaries with cycloheximide (CHX) to stall elongating ribosomes prior to stress treatment [52]. We found a 30 minute CHX pretreatment strongly inhibited heat shock and NaArs-induced stress granules (Figure 6D-F). Further, while CHX did not reduce P-body granule intensity under stress, it did decrease overall P-body granule size in nurse cells suggesting P-bodies may enlarge during stress by sequestering naked mRNAs following ribosomal runoff (Figure 6G-H).

To test this further, we investigated a set of maternal mRNAs with differential translation and P-body associations throughout oogenesis. *Orb* is translationally repressed by P-body protein Cup in nurse cells while actively translated in oocytes throughout oogenesis [53, 54]. *Grk* is translated in mid-stage oocytes and associates with the periphery of P-bodies, and *bcd* is not translated until stage 14, but exists within the P-body core in oocytes [55–57].

To determine which types of mRNAs are used for stress granule seeding, we dissected eGFP-Rin ovaries, exposed them to no stress, 36°C or 500uM NaArs for 1.5 hours and performed hybridization chain reaction (HCR) using probes for the mRNAs mentioned above. We focused on nurse cells as differences in Rin localization with and without stress made for clearer analysis. One of the maternal mRNAs, *grk* was primarily diffuse throughout the nurse cell cytoplasm but relocalized to perinuclear nuage following both heat shock and NaArs-induced stress (Figure 7A and Supplemental Figure 8A). This led to a modest but significant increase in colocalization with Rin that was seen in both the perinuclear nuage as well as in cytoplasmic granules (Figure 7A *circles*). In contrast, the two mRNAs with known P-body core associations, *bcd* and *orb,* were localized to the perinuclear nuage prior to stress, likely due to interactions with P-body proteins (Supplemental Figure 8A-B). During stress, signal for both increased in intensity around the perinuclear nuage and had increased colocalization with Rin (Figure 7B-C). While Pearson correlations between Rin and *grk* and Rin and *bcd* were relatively low, with these mRNAs localized primarily on the periphery of Rin granules, Rin and *orb* had much stronger colocalization under stress as evidenced by numerous Rin granules overlapping with high levels of *orb*. Of note, not all Rin granules contained *orb* RNA (Figure 7C).

**Figure 7:**
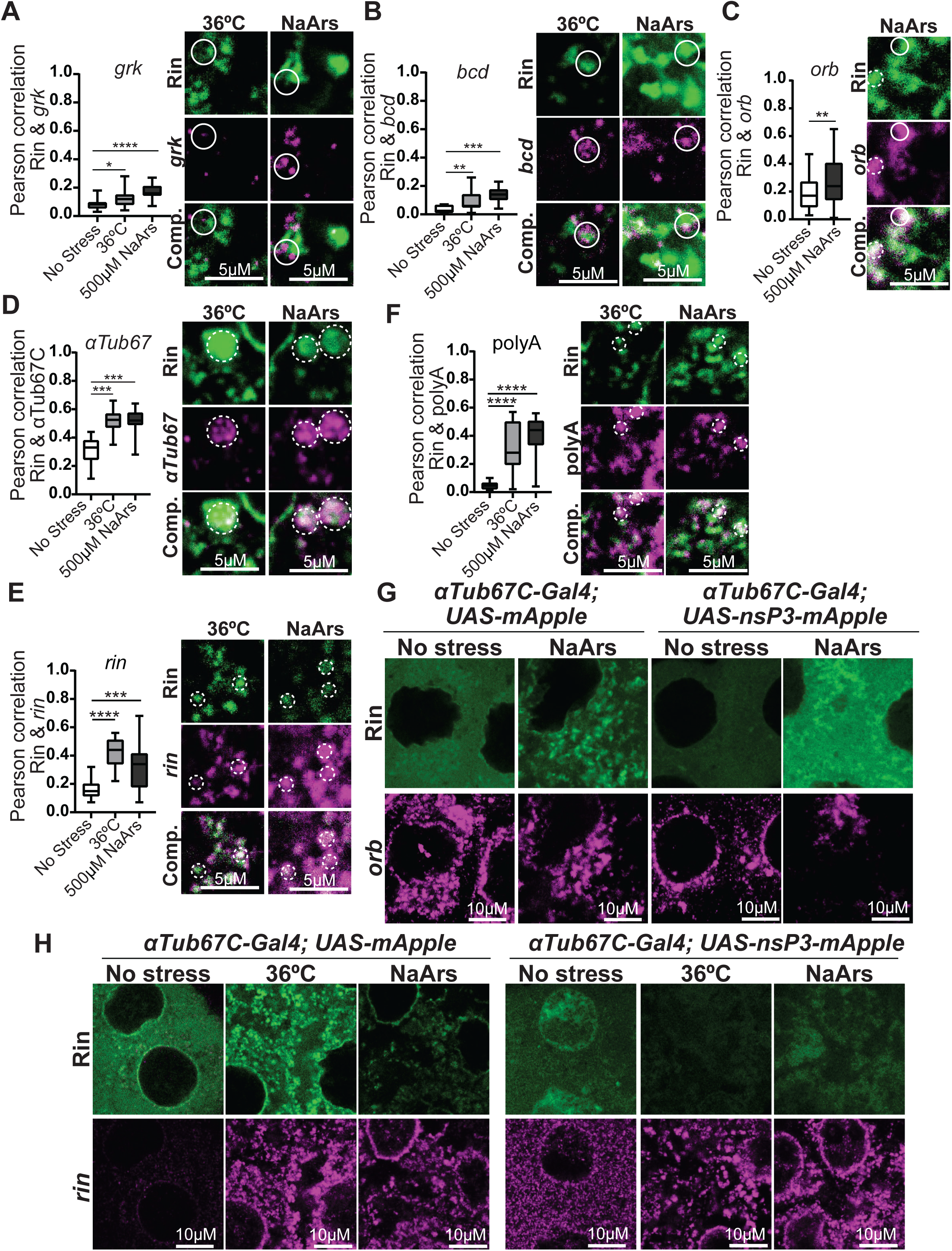
*mRNAs* differentially relocalize during stress. A-F) *left:* Pearson correlation of Rin protein with indicated mRNA in s5-10 NCs. Unpaired Welch’s t-test with Bonferroni correction. Ns: *grk ≥* 17, *bcd* ≥ 8, *orb* ≥ 29, *αTub67C* ≥ 17, *rin* ≥ 20, PolyA ≥ 12, *p ≤ 0.025, **p ≤ 0.01, ****p ≤ 0.0001; and *right:* representative HCR eGFP-Rin + 36°C and NaArs stress for 1.5 hours and treated with probes detecting indicated mRNA. Solid circles indicate regions of mRNA docking next to Rin, and dashed circles indicate regions where mRNA strongly colocalizes with Rin protein. G) Representative HCR images of eGFP-Rin (green) + ovaries coexpressing mApple or nsP3-mApple (channel not shown) in germ cells exposed to no stress or 500uM NaArs stress for 1.5 hours and treated with a probe that detects *orb* (magenta). H) Representative HCR images of eGFP-Rin (green)+ ovaries coexpressing mApple or nsP3-mApple (channel not shown) in germ cells exposed to no stress, 36°C, or 500uM NaArs for 1.5 hours and treated with a probe that detects *rin* mRNA (magenta).

However, as all maternal mRNAs are translationally repressed in nurse cells, we also looked at *αTub67C*, and *rin* which are highly expressed and translated in nurse cells [34, 58]. Under no stress, *αTub67C* and *rin* mRNAs were diffuse throughout the nurse cell cytoplasm (Supplemental Figure 8C-D). Upon stress, both readily relocalized to perinuclear nuage and cytoplasmic granules positive for eGFP-Rin (Figure 7D-E). Similar results were obtained using a polyA probe, though overall colocalization with Rin was reduced (Figure 7F and Supplemental Figure 8D).

Rin/G3BP1 is classically thought to be the primary stress granule nucleator and one of the first RBPs to bind mRNAs following translational inhibition [59]. While the results above support Rin interacting with highly translated mRNAs during stress, it is unclear whether Rin brings these mRNAs to P-body stress granule hybrids or whether the mRNAs get recruited independently of Rin. To differentiate between these two possibilities, we utilized a short α-virus peptide, nsP3, which we previously showed robustly inhibited stress granule formation in flies by blocking Rin dimerization [60]. Coexpression of nsP3 in germ cells of eGFP-Rin+ ovaries blocked both heat shock and NaArs-induced stress granule formation (Figure 7G-H and Supplemental Figure 8D). However, nsP3 did not prevent *orb, rin, αtub67C,* or PolyA+ mRNAs from localizing to perinuclear nuage following 36°C and NaArs stress (Figure 7G-H and Supplemental Figure 8D). This data suggests that in germ cells, mRNAs accumulate in P-bodies independently of the stress granule nucleator Rin, and Rin seeds primarily on mRNAs already sequestered in P-bodies.

## Discussion

Our understanding of stress induction and stress granule formation has largely come from studying these pathways in mammalian cell culture [3, 61]. For the most part, these findings have been recapitulated in *Drosophila* S2 cells, with the exception of Torc2 dependence for heat shock induced stress granules [3, 42]. Here we set out to explore how stress granule formation occurs in *Drosophila* ovaries where both germ cells and somatic cells reside, and where P-bodies are the primary translational regulators. We find that most cells within the ovary across developmental stages have the capacity to respond to stress. Further, we find stress granule formation in both germ and somatic cells occurs independently of known canonical stress response pathways. Finally, we identify P-bodies as important sites of stress granule seeding in germ cells.

The role of P-bodies in post-transcriptional gene regulation has been widely explored. In *Drosophila* ovaries P-bodies contain numerous translational regulators important for inhibiting, transporting, and protecting maternal mRNAs prior to fertilization [26, 27]. Whether this left room for stress granules, whose primary role is sequestering and protecting mRNAs following stress, was therefore not entirely clear. Our data show the stress granule nucleator, Rin, can form granules in response to both heat shock and NaArs, and does so largely in germ cells by coalescing *with* P-bodies. This interaction results in distinct granule formation across cell types and developmental stages including localizing to perinuclear nuage in nurse cells, existing more diffusely in early-stage oocytes, and as more defined foci in late-stage oocytes [49].

Our most surprising results however, show that *Drosophila* ovary stress granules induced by both heat shock and NaArs form largely independently of p-eIf2α, Torc2 activation, and Torc1 inhibition. While possible compensatory mechanisms between ISR and Torc2 pathways could explain these results, we did not see consistent upregulation of ISR or Torc2 pathways in response to NaArs or heat shock to support this. We also observed inconsistencies with translational repression. While translation was inhibited in the presence of NaArs, this was not apparent in our heat shock experiments, though due to experimental design, we have not ruled out translational repression that can be rapidly reversed. Further, inhibiting eIF2α phosphorylation had no impact on translational inhibition in NaArs treated samples (Supplemental Figure 6A, C), suggesting an alternative translational inhibition mechanism is at play. In support of this, CHX, which stalls elongating ribosomes, *did* significantly inhibit both heat shock and NaArs-induced stress granules, supporting some level of translational inhibition in the presence of both stressors. Disassembly of the cap binding protein complex, eIF4F, was implicated decades ago in heat shock-induced translational inhibition in *Drosophila* embryo lysates [62, 63]. While this mechanism has support across multiple model systems of heat shock, it has not been considered for NaArs induced stress [62–67]. We believe this is a viable mechanism to explore in future studies.

The lack of requirement for ISR activation in *Drosophila* ovary stress granule formation may be a unique feature of ovaries across species. Both sea urchin and mouse oocytes have elevated levels of p-eIF2α, which becomes dephosphorylated upon fertilization [43, 44]. In mice, this is associated with elevated p-GCN2 levels as well [43]. How does chronic activation of the ISR impact cellular stress responses? Recent reports have shown that chronic ISR activation, and eIF2α phosphorylation through low levels of stress, weakens the ability of cells to form stress granules in response to extreme acute stressors [68]. Further, it was shown that chronic stress also disrupts stress granule docking on P-bodies by lowering UBAP2L levels [69]. In *Drosophila* ovaries, we do not observe any obvious defects in stress granule formation, despite chronically elevated p-eIF2α levels. Instead, eIF2α^S50A^ mutants were also able to robustly induce stress granules, suggesting an alternative mechanism promotes stress granule formation. To our knowledge, this is the first example of NaArs-induced stress granules occurring independently of ISR activation.

Our data suggests P-bodies, rather than the stress granule nucleator Rin, play a critical role in mRNA sequestration in the germline during stress. Given the timing of P-body enlargement and timing and location of Rin recruitment, we hypothesize that P-bodies primarily engage with translationally stalled mRNAs first and gradually recruit stress granule proteins to help reassemble translation initiation factors on mRNAs. This model has been previously suggested for yeast P-body-stress granule interactions in response to glucose deprivation [70, 71]. A number of observations support this model. First, P-body enlargement, but not P-body intensity is inhibited by CHX. This suggests P-bodies contain a core set of translationally silent mRNAs that are not exchanged with polysomes, but their enlargement during stress is due to novel sequestration of previously polysome-bound mRNAs. Second, we observed minimal impact of RNase on both P-bodies and stress granules during stress, suggesting mRNAs are consistently bound by RNA binding proteins within the *Drosophila* germline. P-bodies and polysomes have been previously shown to localize next to each other in multiple model systems prior to stress [72], whereas stress granules need to assemble following stress. We suspect the proximity of available P-body proteins to polysomes rather than a delayed onset of stress granule formation would favor a scenario where RNAs were more protected and less susceptible to RNase degradation. Of note, previous experiments looking at the impact of RNase A on P-body formation in ovaries did see a more dramatic P-body disassembly [36]. This earlier study permeabilized ovaries prior to RNase A treatment, which may have helped destabilize protein-protein interactions, and made mRNA within P-bodies more accessible prior to RNase treatment. In support of our hypothesis, heat shock-induced yeast mRNPs were recently shown to be RNase resistant due to mRNAs being coated by the eIF4F scaffolding protein eIF4G [67]. Given we have not identified the mechanism by which translation is inhibited in ovaries, these results lend further support that disruption of the cap binding complex may facilitate both translational inhibition and stress granule formation in *Drosophila* ovaries. Third, we observed a gradual decrease in Me31B signal over time during stress, which is consistent with stress granule proteins displacing P-body proteins on mRNAs over time. This remodeling of mRNAs could help prime them to reengage with polysomes once a stress is resolved. Support for this model can be found in mammalian cells where most mRNAs found in stress granules are also found in P-bodies during NaArs stress, and regular transfer of mRNAs between P-bodies and stress granules occurs during stress [14, 73].

While the close interaction and mRNA exchange between P-bodies and stress granules may be universal across cell types, the formation of P-body-stress granule hybrids could be a core feature of germ cells or more broadly, stem cells. Similar reports of hybrid granules have been documented in *C. elegans [74, 75].* Stress granule-P-body hybrid granules have also been observed in *Drosophila* intestinal progenitor cells; however in this setting, Rin+ granules formed in response to rapamycin, and accompanied translational inhibition, suggesting the upstream triggers of RNP granule formation may be unique across tissues [49].

We do acknowledge important limitations in our study. Due to technical constraints in antibody penetration of egg chambers, the majority of our experiments used a single stress granule protein, Rin, and a single P-body protein, Me31B, to make broader claims about P-body-stress granule dynamics. Follow up studies would benefit from dissecting individual roles of both P-body and stress granule components in this process. Further, while our western blots reveal global changes in ovaries, we cannot determine if cell signaling events occur across cell types or are limited to a specific cell type. Despite these limitations, our data shed light on the complexity of stress responses in whole developing tissues and provide a basis for expanding our understanding of stress granule formation outside the realms of cell culture.

## Materials and Methods

### Drosophila lines

Genetics and origin of all fly lines can be found in Supplemental Table 1. Me31B-GFP and Tral-RFP lines were kindly gifted by Diana Bratu and Daniel St. Johnston [28]. mCherry-Rin, eGFP-Rin, and eIF2α^S50A^ flies were kindly gifted by Helmut Krämer [46]. All other flies were generated previously by our lab or can be found in BDSC or VDRC repositories.

### Ovary Dissections and Drug treatments

0-2 day old females were raised on fresh food supplemented with yeast for 24-48 hours prior to dissection. Ovaries were dissected in ice cold 1x PBS and incubated in Schneider’s Insect Media supplemented with 2.5% Fly extract and 2% FBS during the course of each stress experiment. Dissections for each condition were staggered to minimize variation in time prior to stress treatment. Drug treatments were used at the following concentrations NaArs (500uM for IHC, 250uM for westerns), puromycin (2ug/ml), RNase A (500ug/mL), and 50ug/mL CHX. For heat-stress conditions, ovaries were placed in temperature-controlled incubators at 36°C or 25°C for indicated time points. For hypoxia experiments, ovaries were incubated in a 12-well dishes within a STEMCELL Technologies hypoxia incubator chamber at 25°C at indicated O2 concentrations. For nutrient deprivation experiments, 0-2 day old virgin females were crossed with WT males and placed on molasses agar or standard fly food for 3, 5 and 10 days.

### Immunohistochemistry

Following stress treatments, ovaries were washed briefly twice with 1x PBS and fixed in 3% Glyoxal at RT for 30-60 min, washed 3x in 1x PBS for 5 minutes each, and permeabilized with PBS + 0.3% Triton and 1uM DAPI for 20 minutes at RT or 3hrs at 4°C. For antibody staining, ovaries were incubated in blocking solution (PBST supplemented with 5% normal goat serum, NGS) for 20 min at RT, then with primary antibodies diluted in blocking solution at 4°C O/N, followed by 3x 15 min washes in 1x PBS and incubated with Alexafluor secondary antibodies + 1uM DAPI for 2 hours at RT followed by 3 more washes in 1x PBS for 15 min each. Ovaries were mounted on slides using prolong glass anti-fade mount (Invitrogen P36980), and imaged using a 63x oil objective on a Zeiss LSM 880 confocal microscope.

Primary antibodies used for IHC: mouse anti dFMR1 (1:20; DSHB 5A11), rabbit anti Cup (1:250; Boster Biological Technology DZ41190), rabbit anti Fruit fly PABP (1:250, Boster Biological Technology, DZ41256), goat anti-mouse 647 (1:500; Invitrogen A21235), and Goat anti rabbit 647 (1:500; Invitrogen A21244).

### HCR

Ovaries were dissected and stressed as above. Following stress, ovaries were washed briefly twice with 1x PBS, fixed in 4% PFA for 1 hour at RT, and permeabilized with PBS + 0.3% Triton and 1uM DAPI for 20 minutes at RT or 3hrs at 4°C. We followed Molecular Instruments protocol for Version 3 probes HCR RNA-FISH protocol for sample in solution (Molecular Instruments). All initiator and hairpin probes were designed by Molecular Instruments. For *αtub67C* HCR (Supplemental Figure 6D), mApple and *αtub67C* probe were in the same channel, with *αtub67C* probe being much brighter. mApple signal was subtracted out using a no probe control image to normalize. As a precaution, we did not perform any statistical analyses on these images.

### Westerns

For fly westerns, ∼10 ovary pairs/condition were dissected as described above, washes briefly two times in 1x PBS and flash frozen in liquid nitrogen. For SUnSET assays, 2ug/mL puromycin was added for 10 min at RT prior to washes. Protein lysates were made following standard procedures. In brief, ovaries were lysed in RIPA buffer containing cOmplete mini protease inhibitors (Millipore Sigma), PhosSTOP, and 0.5mM PMSF, and hand homogenized on ice 20x per sample. Samples were incubated on ice for 10 min followed by an additional round of hand homogenization. The debris was pelleted through centrifugation at 12,000 xg and 4C for 10 minutes and supernatant was transferred to a fresh tube and flash frozen until further use. Lysates were quantified using Pierce BCA Protein Assay Kit according to manufacturer protocol (Thermoscientific). SDS-PAGE and westerns were performed using 60ug of each sample using standard procedures. All primary antibodies were diluted 1:1000: rabbit anti p-eIF2α (CST 9721S), rabbit eIf2α (Abcam AB26197), rabbit p-4EBP1 (CST 2855T), rabbit p-AKT (CST 4060S), rabbit AKT (pan) (CST 4691S), rat anti α-tubulin (Invitrogen MA1-80017), mouse anti puromycin (Millipore MABE343). All HRP conjugated secondary antibodies were diluted 1:5000: goat anti-mouse IgG (Fisher P131430), goat anti-rabbit IgG (Fisher P131463), goat anti-rat IgG (Fisher P131470).

### Image analyses

#### Egg chamber measurements and identification of stress granule positive ROIs

Egg chamber stages were determined through both area measurements and qualitative assessments of nurse cell nuclei [76]. A qualitative assessment was used to denote the presence/absence of granules in each specified ROI. For each cell type and stage, the proportion of ROIs with visible granules were graphed with 95% confidence intervals for a proportion using the binomial approximation to account for small sample size and extreme proportion results.

#### Mander’s colocalization

Colocalization of Rin-GFP with stress granule and P-body markers was performed using Mander’s colocalization method on ImageJ (CITE MANDERS?). In brief, binary images for each channel were created on background subtracted images using user defined thresholds, and proportion of signal overlap within specified ROIs was determined using the Image calculator “AND” function.

#### Pearson correlation

Pearson correlation analyses were performed on hand drawn ROIs using ImageJ’s Coloc 2 pluggin with a bisection threshold regression, and a Costes’ Significance Test using PSF 3.0 and 100 Costes randomizations. Values represent Pearson correlation with no threshold.

#### Partition coefficient

Partition coefficient analysis was performed using ImageJ on background subtracted images by dividing the highest signal intensity by an average of 3 background cytoplasmic intensity measurements in each specified ROI.

#### Follicle cells vs nurse cell comparisons

≥ 10 individual egg chambers s5-10 were used for follicle vs nurse cell comparisons (Figure 5), each containing on average 200-300 stress granules/ROI. Me31B+ fractions were determined in ImageJ by setting thresholds for both Me31B and Rin to only capture signal within granules for each ROI, generating Rin+ masks and calculating the proportion of each mask that contained Me31B signal above threshold. Masks were further used to calculate stress granule size distribution.

### qRT-PCR

For each sample, ∼10 flies/genotype were dissected and flash frozen prior to lysis. Ovaries were resuspended and homogenized in trizol according to manufacturer’s protocol (Invitrogen Trizol). RNA was resuspended in 40uL RNase free water, treated with Turbo DNase, and eluted on a Zymo Clean and Concentrate column prior to cDNA synthesis with iScript kit (Bio-Rad). Q-PCR was performed using Bio-Rad’s SYBR Green 2x master mix. Primers used: Sin1: F: 5’-AACTGGATATTGCCAAGCGAAG-3’, R: 5’-TGTTCAGTGAGCTGGCTCTG-3’; Rictor: F: 5’-CTCCTTATTGCGATTTCACCTACCG-3’, R: 5’-CTGGTTCAAATACAGAGCGTCG-3’. Gpdh1: F: 5’-ATCAAGGGCTTCGACAAG-3’, R: 5’-CATACTTCTTGTCCGTGCAG-3’.

### Quantification and statistical analysis

Categorical variables were compared using Welch’s and multiple unpaired t tests (westerns, qRT-PCR, HCR). Continuous variables were compared using two-way ANOVAs with Dunnett’s multiple comparisons test (Mander’s Coefficient), Tukey’s and Sidak’s multiple comparison tests (Pearson-correlations and partition coefficients), or Kolmogorov-Smirnov and Mann Whitney test (particle size and distribution calculations), as appropriate. All statistical tests and p-value calculations were obtained using GraphPad Prism.

## Resource availability Lead contact

Requests for further information and resources should be directed to and will be fulfilled by the lead contact, M. Rebecca Glineburg

## Materials availability

This study did not generate new unique reagents

## Data and code availability

- All processed and raw data reported in this paper, including microscopy images, western blots, and data files, will be shared by the lead contact upon request
- This paper does not report original code
- Any additional information required to reanalyze the data reported in this paper is available from the lead contact upon request.

## Acknowledgements

This work was funded by Chapman University’s FGRSC and Schmid Research Fellowship.The authors would like to thank Lindsay Waldrop for her assistance in graphing the data in Figure 5.

## Author Contributions

M.R.G. conceived and supervised the project, and performed and analyzed half the experiments. S.E. and C.N. performed and analyzed time course, Mander’s correlation and S50A experiments. K.N. and E.Y.J. performed and analyzed HCR experiments. Y.T. performed and analyzed Sin1 experiments. J.P. performed and analyzed nutrient deprivation experiments. J.K., J.O., and H.A. performed and analyzed CHX and RNase experiments with assistance from M.R.G. K.W. performed western blots with assistance from M.R.G. M.R.G., S.E. and C.N. generated figures. M.R.G. wrote the original manuscript draft with review and editing by S.E., C.N., Y.T., and K.N.

