## Supplemental Figure 1 for "Stress granule formation in *Drosophila* ovaries occurs independently of ISR and TOR activation via seeding on P-body sequestered mRNAs"

**A**

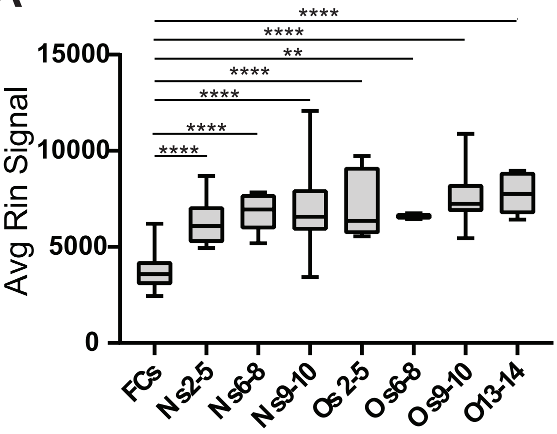


**B**

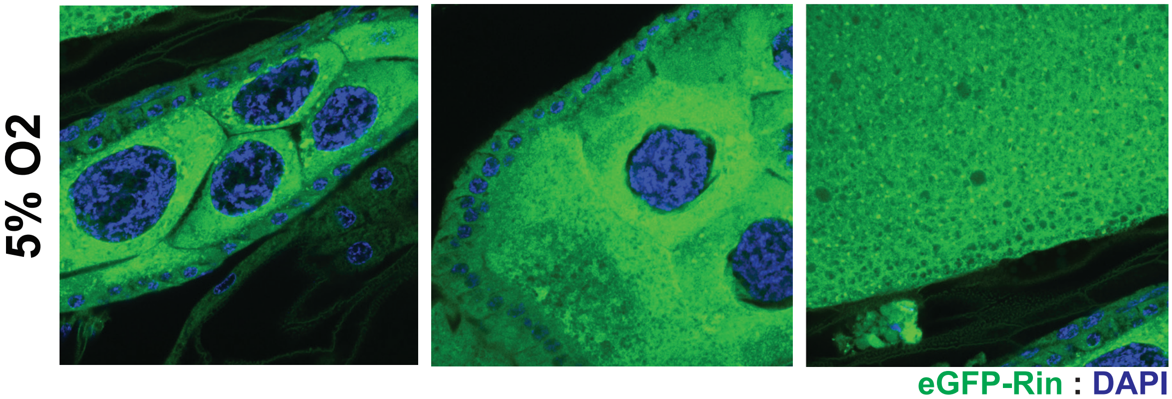


**C**

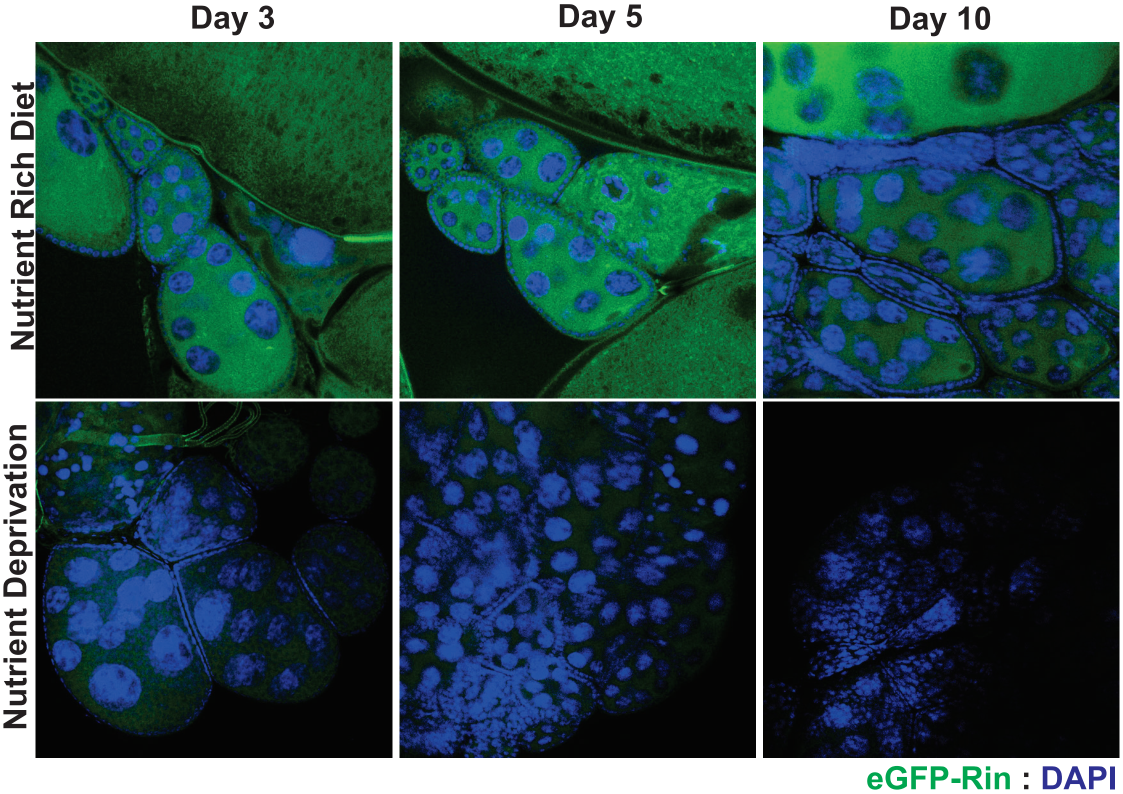


**Supplemental Figure 1: Stress granules do not robustly form in response to hypoxia or nutrient deprivation.** A) Quantification of average Rin signal intensity measured by IF of mCherry-Rin+ ovaries across different cell types and developmental stages. Bars represent mean +/- stdev. N ≥ 4. B) Representative images of eGFP-Rin+ ovaries exposed to hypoxia for 2 hours. C) Representative images of eGFP-Rin+ ovaries from non-virgin female flies expose to nutrient rich or nutrient deprivation (molasses agar) for indicated time points.
