## Supplemental Figure 2 for "Stress granule formation in *Drosophila* ovaries occurs independently of ISR and TOR activation via seeding on P-body sequestered mRNAs"

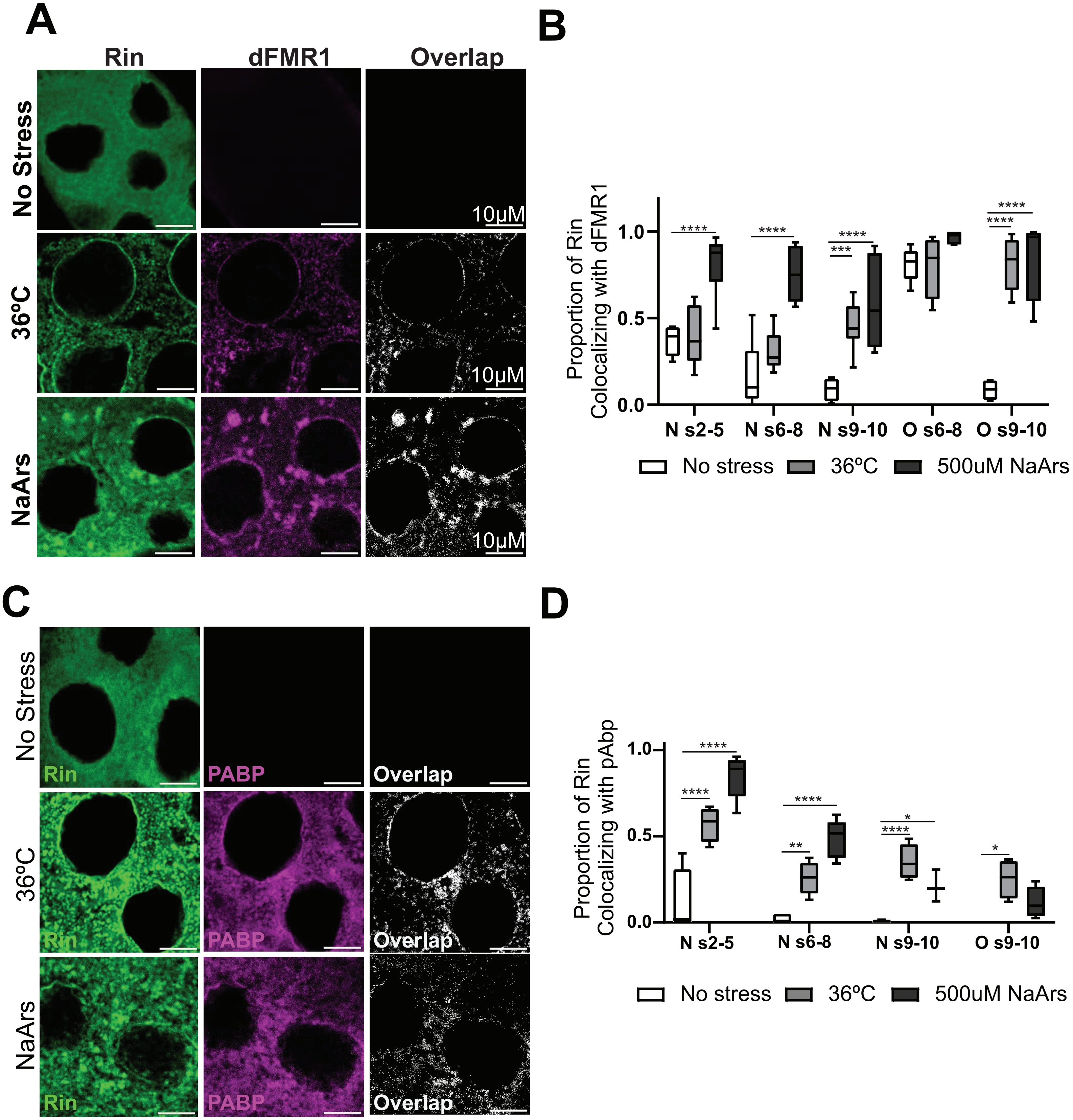



**Supplemental Figure 2: Rin localizes with stress granule markers during heat shock and NaArs induced stress.** A,C) Representative immunofluorescent images of Rin-eGFP+ mid-stage (s6-8) nurse cells exposed to no stress, 36ºC heat shock, or 500uM NaArs for 2 hrs and stained with dFMR1 (A) or pAbp (C) antibody. Right column: Mander’s colocalization analysis. B,D) Proportion of Rin-eGFP above threshold in different stage oocytes or nurse cells exposed to no stress, 36ºC, or 500uM NaArs for 2 hrs, that colocalizes with indicated stress granule proteins above threshold. B,D) Two-way ANOVA with Dunnett’s multiple comparison tests. Ns: B: $\geq 4$, D: *O s9-10 N=2, all other conditions $\geq 3$ **$p \leq 0.01$, ***$p \leq 0.001$, ****$p \leq 0.0001$.
