## Supplemental Figure 3 for "Stress granule formation in *Drosophila* ovaries occurs independently of ISR and TOR activation via seeding on P-body sequestered mRNAs"

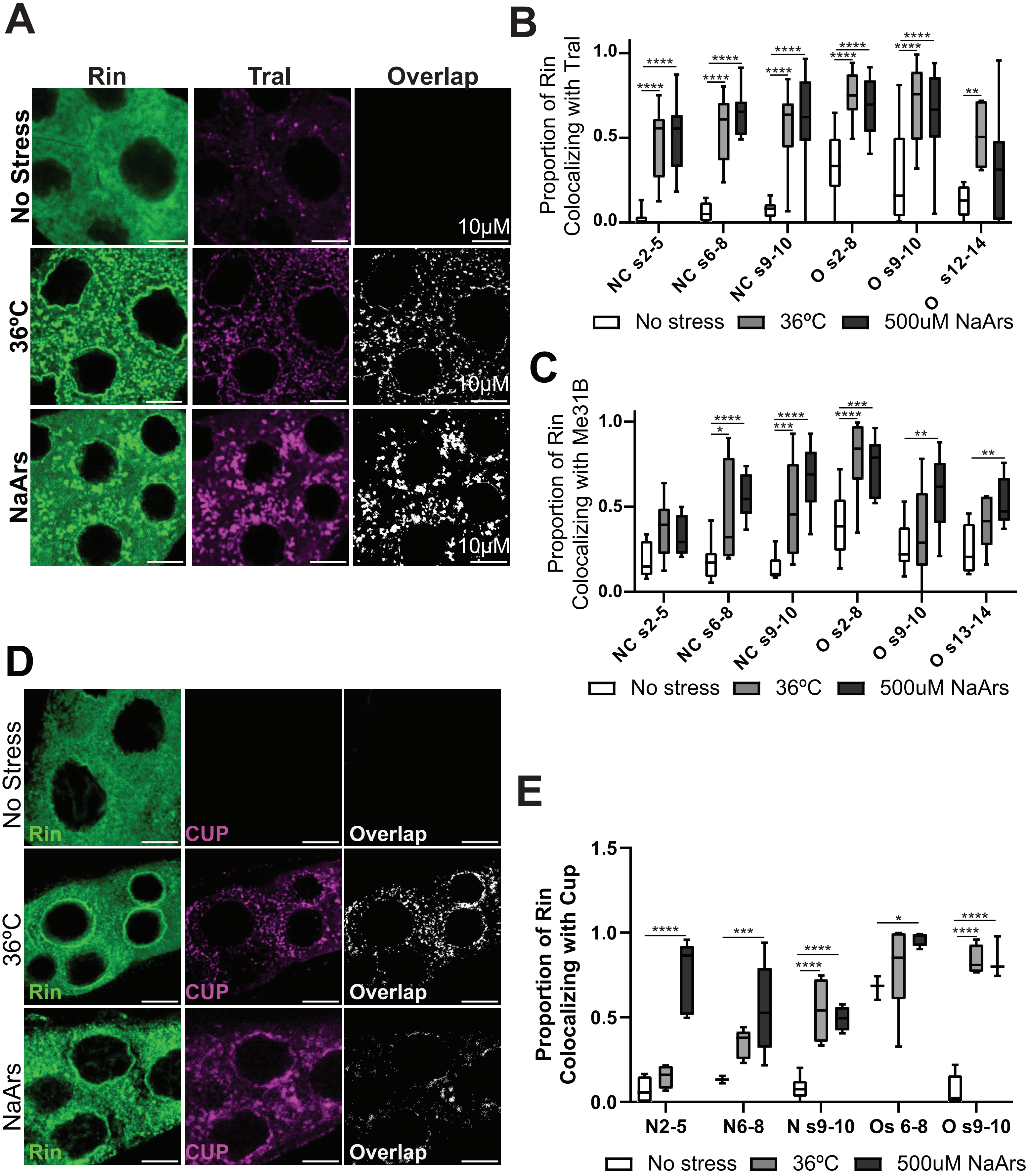

**Supplemental Figure 3: Rin localizes with P-body markers during heat shock and NaArs induced stress**
A) Representative immunofluorescent images of Tral-RFP+, eGFP-Rin+ mid-stage (s6-8) nurse cells exposed to no stress, 36ºC, or 500uM NaArs for 2 hrs. Right column: Mander’s colocalization analysis. B-C) Quantification of proportion of Rin-GFP above threshold at different stage oocytes or nurse cells exposed to no stress, 36ºC, or 500uM NaArs for 2 hrs, that colocalizes with indicated endogenously tagged P-body proteins. D) Representative images of eGFP-Rin+ ovaries exposed to indicated stressors for 2 hrs and stained with anti-Cup antibody. E) Proportion of Rin-GFP above threshold at different stage oocytes or nurse cells exposed to no stress, 36ºC, or 500uM NaArs for 2 hrs, that colocalizes with Cup. B,C,E) Two-way ANOVA with Dunnett’s multiple comparison tests. Ns: $B \geq 5$, $C \geq 5$, $E \geq 3$, **$p \leq 0.01$, ***$p \leq 0.001$, ****$p \leq 0.0001$.
