## Supplemental Figure 4 for "Stress granule formation in *Drosophila* ovaries occurs independently of ISR and TOR activation via seeding on P-body sequestered mRNAs"

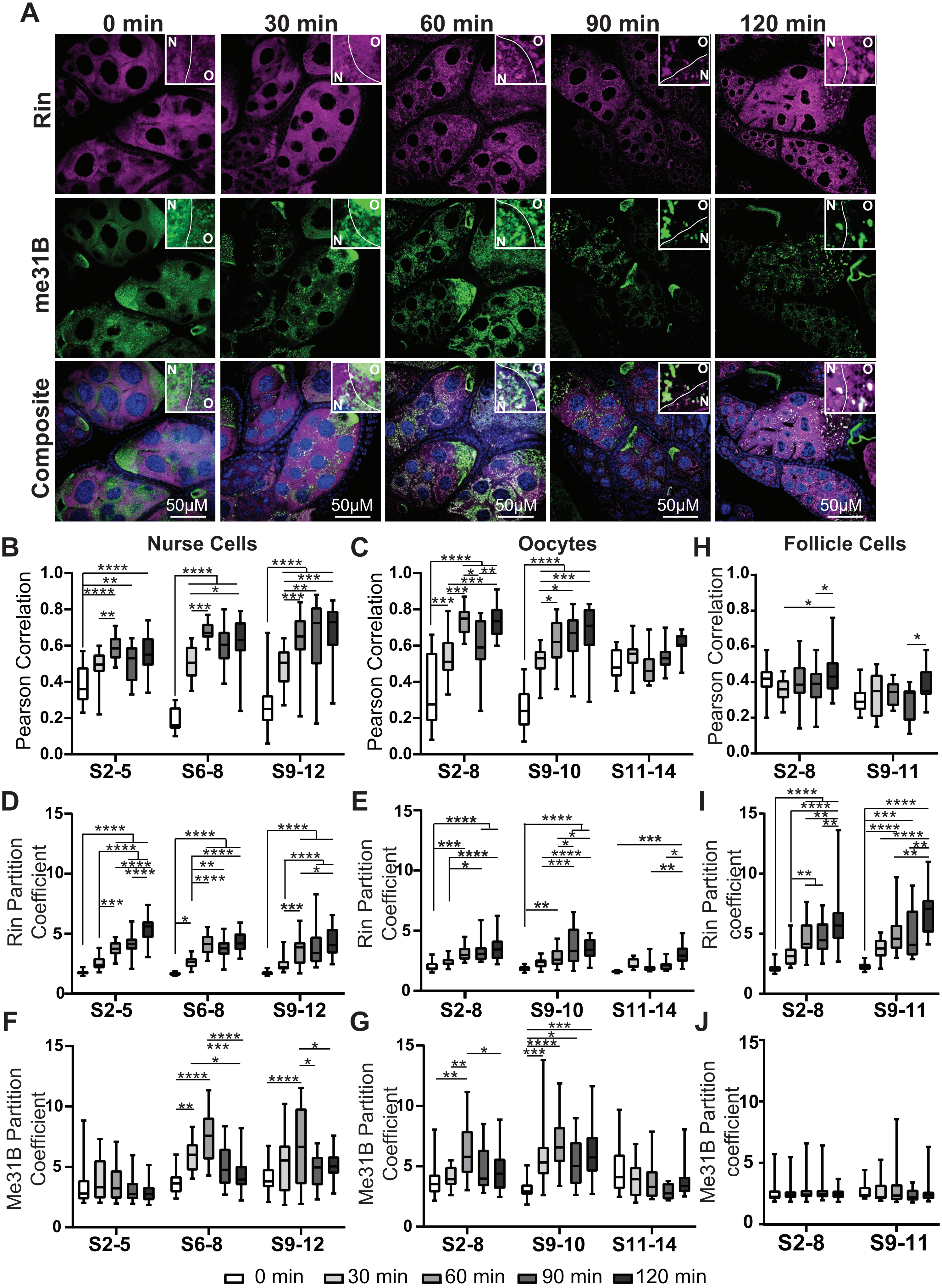

**Supplemental Figure 4: NaArs-induced stress granule formation differs across time, cell types, and developmental stages**. A) Representative IHC images of me31B-GFP; mCherry-Rin positive ovaries exposed to 500uM NaArs at indicated time points. Inlays are zoomed in portions of nurse cell (N) and oocyte (O) boundaries in midstage egg chambers. B, C, H): Pearson correlation of GFP and mCherry signal across developmental stages and time for nurse cells (B), oocytes (C), and Follicle cells (H). D, E, I) Quantification of Rin partition coefficient of nurse cells (D), oocytes (E), and follicle cells (I). F, G, J) Quantification of me31B partition coefficient of nurse cells (F), oocytes (G), and follicle cells (J). Bars represent quartiles +/- , Ns: nurse cells $\geq 12$, oocytes $\geq 7$, follicle cells $\geq 10$. Two-way ANOVA + Tukey’s multiple comparisons test **$p \leq 0.001$, ***$p \leq 0.0001$, ****$p \leq 0.00001$.
