## Supplemental Figure 5 for "Stress granule formation in *Drosophila* ovaries occurs independently of ISR and TOR activation via seeding on P-body sequestered mRNAs"

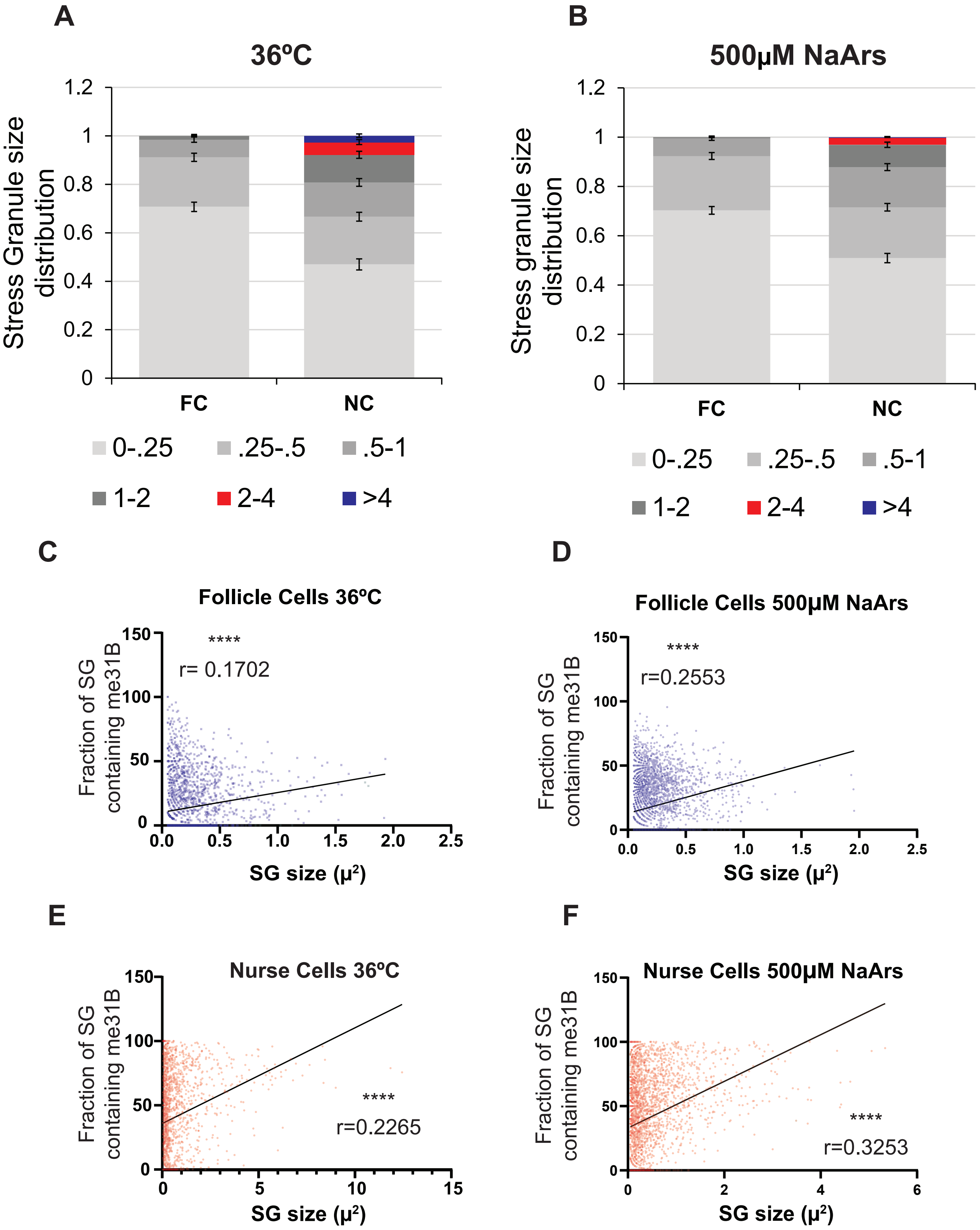

**Supplemental Figure 5. Stress granule size and association with me31B are increased in nurse cells relative to follicle cells.** A-B) Quantification of stress granule size distribution in follicle cells (FC) and nurse cells (NC). Error bars represent 95% confidence intervals. Sizes are in uM2. C-F) Graphs showing relationship of stress granule size and me31B + fraction in indicated cell types following 2 hours of 36ºC or 500uM NaArs. Simple linear regression, ****$p<0.0001$.
