## Supplemental Figure 6 for "Stress granule formation in *Drosophila* ovaries occurs independently of ISR and TOR activation via seeding on P-body sequestered mRNAs"

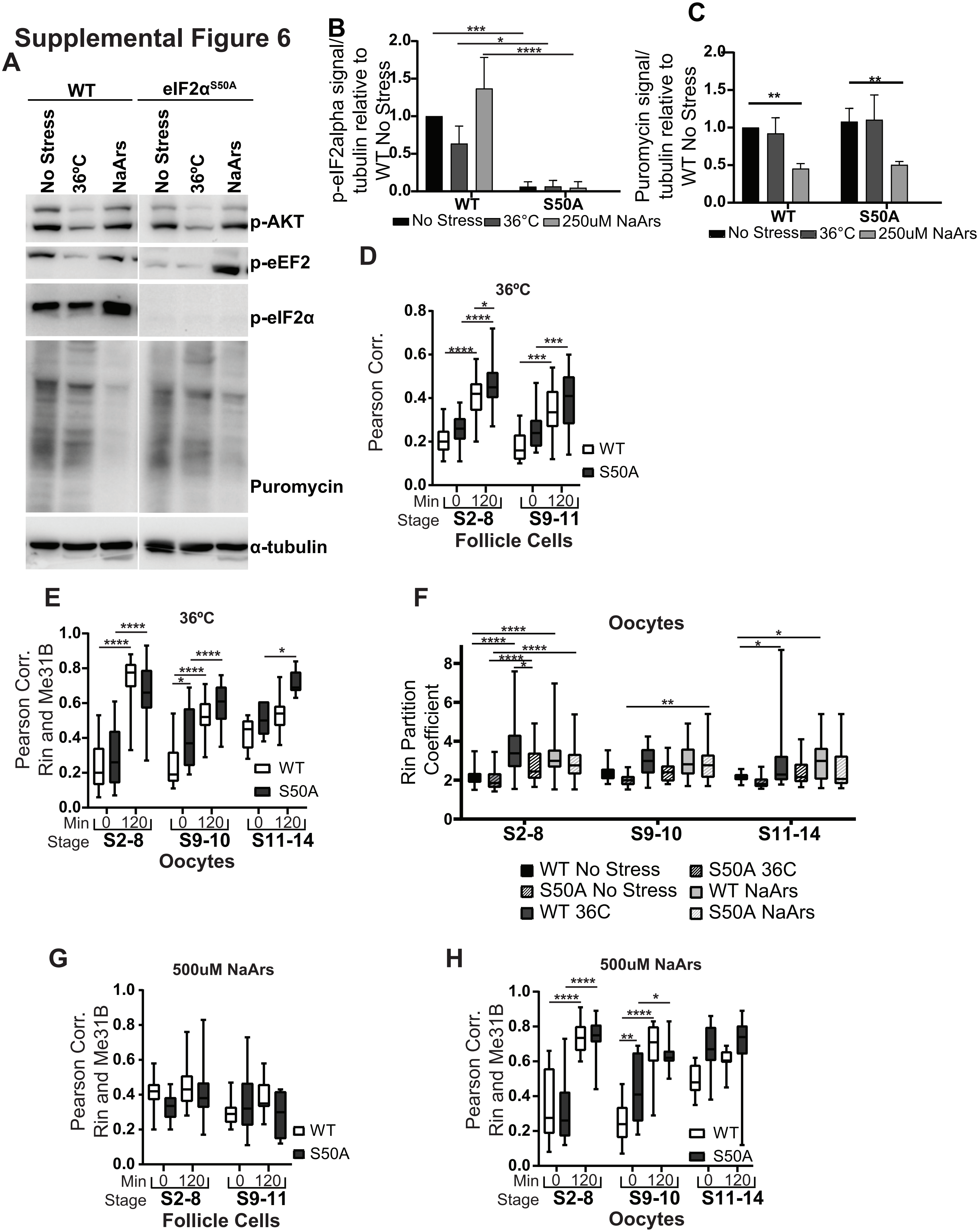

**Supplemental Figure 6: eIF2alpha phosphorylation is not required for translational inhibition or stress granule formation in response to stress.** A) Representative western blot of WT and eIF2alphaS50A ovary lysates exposed to no stress, 36ºC or 250uM NaArs for 1.5 hours. B) Quantification of p-eIF2alpha normalized to tubulin, relative to WT no stress. Two-way ANOVA with Sidak’s multiple comparisons test, n=3, $*p \leq 0.05$, $***p \leq 0.001$, $****p \leq 0.0001$. C) SUnSET assay quantification. Puromycin normalized to tubulin, relative to WT no stress. Two-way ANOVA with Tukey’s multiple comparison test. N=3, $**p < 0.01$. D,E, G, H) Quantification of Pearson correlation between Rin and Me31B in follicle cells at 36ºC (D), oocytes at 36ºC (E), oocytes in 500uM NaArs (G), and follicle cells at 500uM NaArs (H). F) Quantification of Rin partition coefficient in WT and $eIF2alpha^{S50A}$ oocytes exposed to indicated stressors. D-H) Two-way ANOVA, with Tukey’s multiple comparison test. D) ns: s2-8 $\geq 24$, s9-11 $\geq 10$, E) ns: s2-8 $\geq 11$, s9-10 $\geq 11$, s11-14 $\geq 7$, F) ns: s2-8 $\geq 27$, s9-10 $\geq 18$, s11-14 $\geq 16$. G) ns: s2-8 $\geq 14$, s9-11 $\geq 9$, H) ns: s2-8 $\geq 9$, s9-10 $\geq 9$, s11-14 $\geq 7$, $*p < 0.05$ $**p \leq 0.01$, $***p \leq 0.001$, $****p \leq 0.0001$.
