## Supplemental Figure 7 for "Stress granule formation in *Drosophila* ovaries occurs independently of ISR and TOR activation via seeding on P-body sequestered mRNAs"

**A**

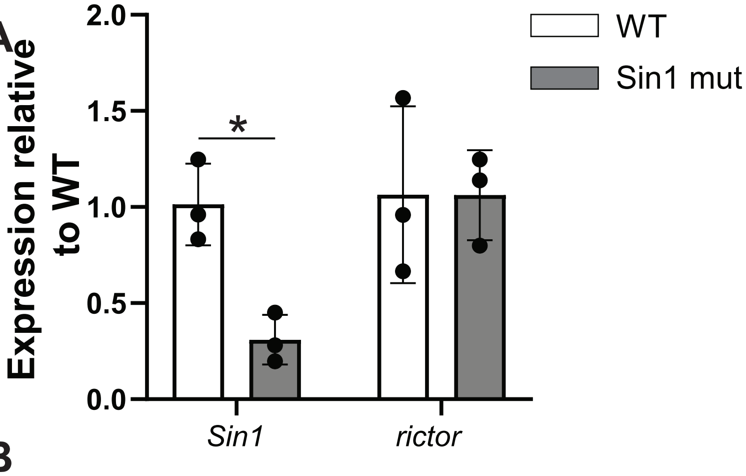


**B**

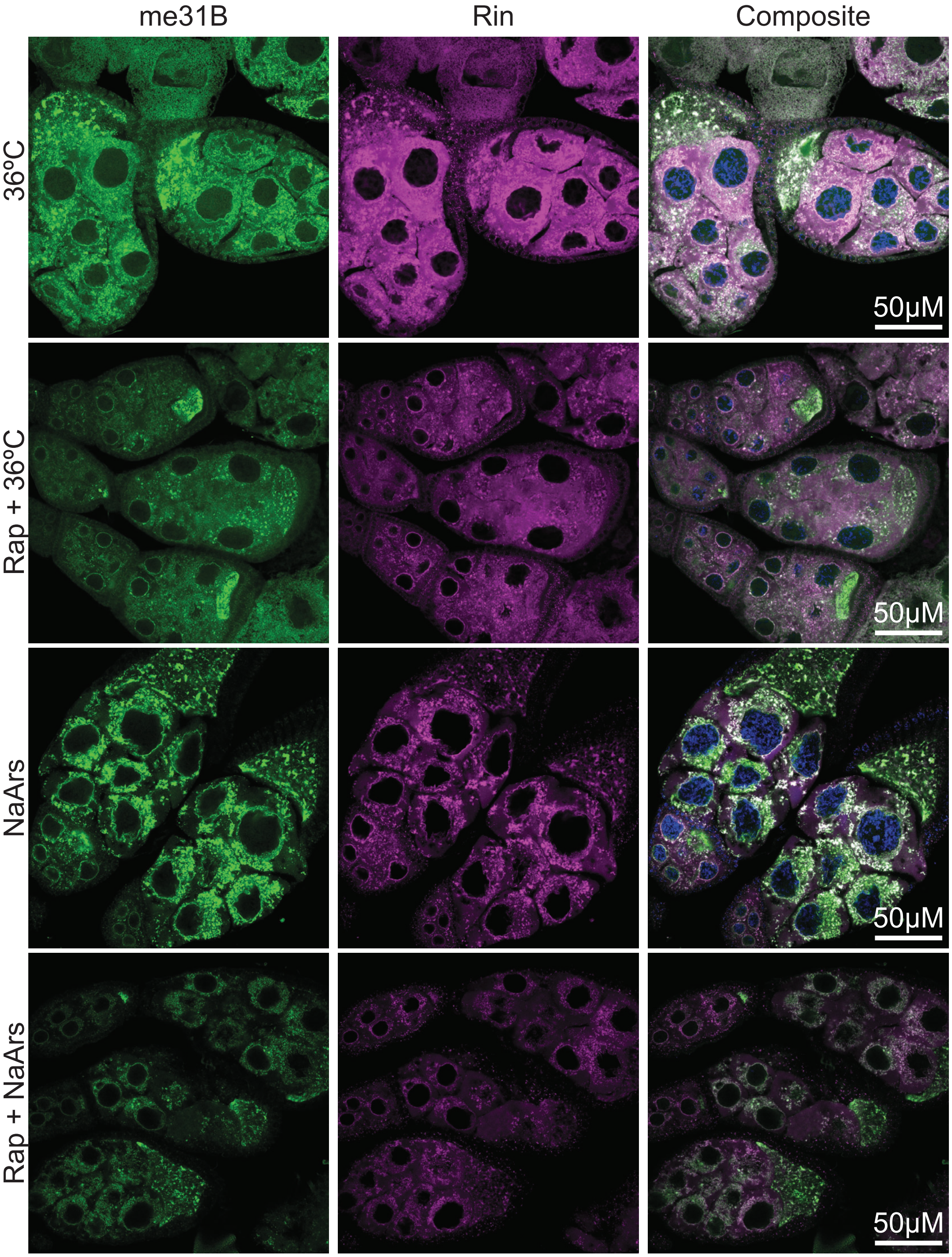

**Supplemental Figure 7: TOR inhibition does not prevent stress granule formation.** A) qRT-PCR data for Sin1 and rictor mRNA in WT vs Sin1-/- mutant ovaries. Bars represent mean +/- stdev. Multiple unpaired t tests with Bonferroni correction, $n=3$, $*p<0.025$. B) Representative IF images of me31B-GFP; mCherry-Rin expressing ovaries pretreated with no drug or 1mM Rapamycin for 30 minutes followed by 1.5 hrs in 36ºC or 500uM NaArs.
