## Supplemental Figure 8 for "Stress granule formation in *Drosophila* ovaries occurs independently of ISR and TOR activation via seeding on P-body sequestered mRNAs"

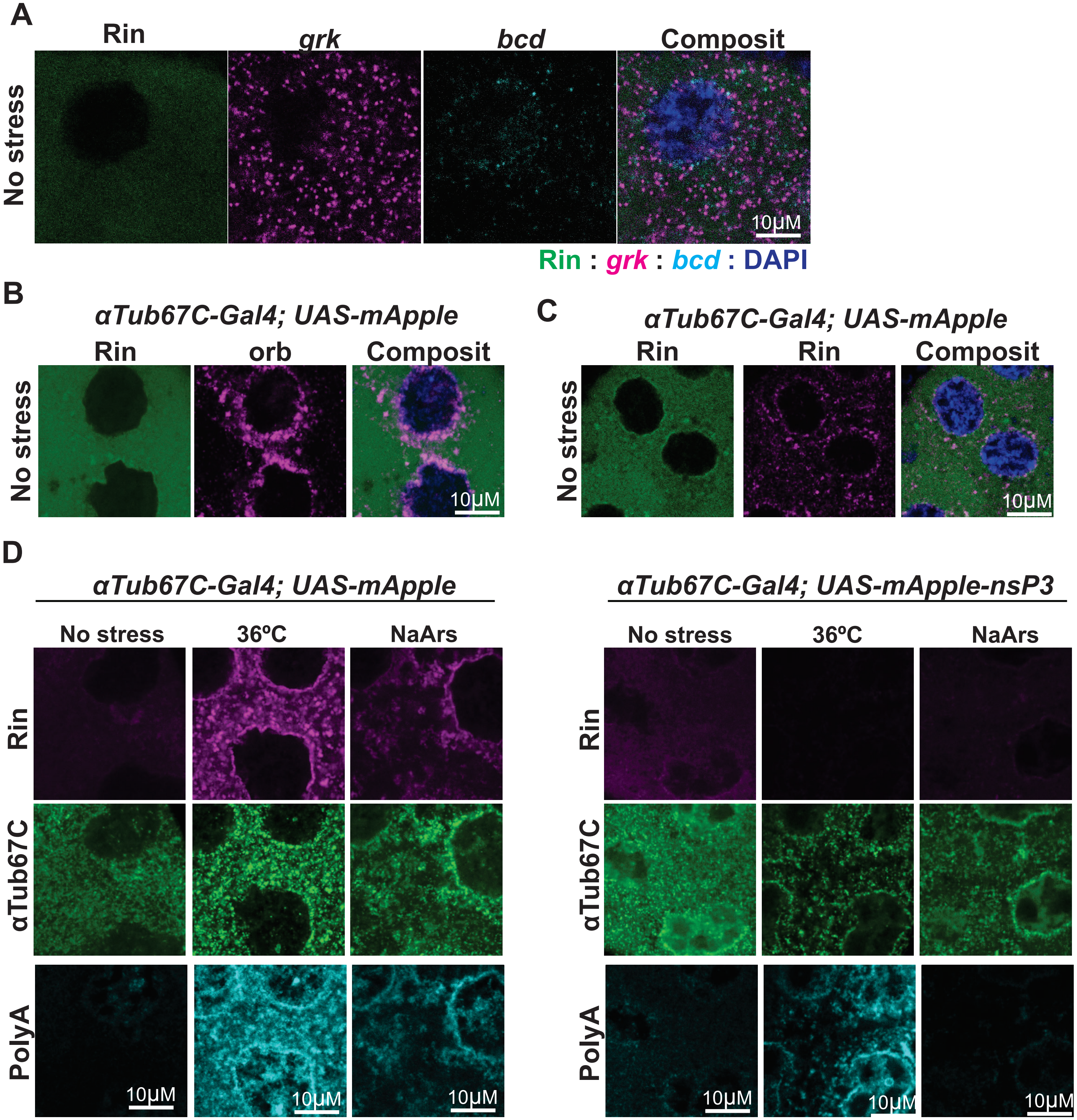


**Supplemental Figure 8: Translationally competent mRNAs localize to P-bodies independently of Rin.** A) Representative images of eGFP-Rin+ nurse cells in 1.5 hours of no stress, followed by HCR probing for grk (magenta) and bcd (cyan) mRNAs. B) Representative images of eGFP-Rin+, mApple+ (control) nurse cells in 1.5 hours of no stress, followed by HCR probing for orb (magenta) mRNA. C) Representative images of eGFP-Rin+, mApple + (control) nurse cells in 1.5 hours of no stress, followed by HCR probing for rin mRNA. D) Representative images of eGFP-Rin+, mApple + (control) or nsP3-mApple nurse cells in 1.5 hours of no stress, 36ºC or 500uM NaArs, followed by HCR probing for αTub67C or PolyA mRNA.

### Supplemental Table 1. Drosophila Fly lines

| Fly Line | Figures | Origin |
| --- | --- | --- |
| FlyFos028942(pRedFlp-Hgr)(rin[36711]::2XTY1-SGFP-V5-preTEV-BLRP-3XFLAG)dFRT | S1, S2, S3 | [78], VDRC 318907 |
| Tral-RFP/Sb | S3 | Daniel St. Johnston |
| y[1] w[*]; P{w[+mC]=PTT-GB}me31B[CB05282] | 2, 3, 4, 5, 6, S3,S4, S5, S6, S7 | BDSC 51530 |
| Cyo/sp; mCherry-Rin/Tm6B | 1, 2, 3, 4, 5, 6, S1, S3, S4, S6, S7 | Helmut Krämer |
| w*, eIF2alpha[S50A]; CyO/Sp | 4, S6 | Helmut Krämer |
| cyo;sp1; eGFP-Rin/TM6B | 7, S3, S8 | Helmut Krämer |
| W[1118] | 4, 5, S6 | BDSC 3605 |
| w[1118]; PBac{w[+mC]=RB}Sin1[e03756]/Cyo | 5 | BDSC18188 |
| UASz mApple-nsP3/Cyo | 7, S8 | [59] Our lab |
| UASz mApple/Cyo | 7, S8 | [59] Our lab |
